# PhysiSpatial: simulating drug response on spatial transcriptomics-derived tumour architecture with controlled geometric references

**DOI:** 10.64898/2026.12.04.769117

**Authors:** Alejandro Madrid-Valiente, Alfonso Valencia, Arnau Montagud

**Affiliations:** Barcelona Supercomputing Center (BSC-CNS), Barcelona, Spain; Catalan Institute for Research and Advanced Studies (ICREA), Barcelona, Spain; Institute for Integrative Systems Biology (I2SysBio), CSIC-UV, Valencia, Spain

**Keywords:** spatial transcriptomics, data integration, agent-based modelling, multiscale modelling, drug penetration, model benchmarking

## Abstract

Spatial transcriptomics (ST) preserves tissue architecture but is analysed as a static snapshot. We use PhysiSpatial, an automated workflow that converts ST-derived annotations into simulation-ready PhysiBoSS inputs, to simulate drug response on a tumour architecture taken from a public 10x Visium breast cancer block, including its vascular layout and transcriptomics-informed intracellular Boolean model variants. Vascular layout and exposure conditions together produced distinct treatment outcomes across 85 simulations. Interpreting those outcomes requires a reference, and no measured drug distribution is available for this tissue; we therefore define a set of controlled geometric reference simulations and an outcome-based distance readout against which the tissue-derived results can be read. The reference set, which we deposit as reusable test cases, comprises prism, cylinder and sphere configurations spanning planar, radial and isotropic drug exposure; the reference used throughout is the cylinder, the vessel-centred configuration, which we also embed in a tissue-scale domain with a shorter source column, where effective penetration is weaker. Effective drug accessibility is summarised by the minimum effective distance, *d*_min_, defined as the minimum across source regions of the mean in-plane distance to the 20 nearest surviving tumour cells at steady state. In simulations initialised from sample-derived endothelial positions, d_min_ was set by the same isolated vessel in all 27 conditions analysed and agreed with the vessel-centred cylinder reference to within approximately one cell diameter (17 µm) in 15 of the 23 conditions compared, and exceeded it at the highest concentration compared for four of the five diffusion coefficients. Residual cells of the most drug-sensitive model variant lay farther from the nearest vessel than the other surviving cells of their simulation in all nine simulations in which they persisted (exact sign test, p = 0.004), and an imposed loss of FADD allowed that residual population to expand in four of five replicates.

## Introduction

Cancer drug response is shaped not only by tumour genotype but also by tissue architecture. Poorly perfused or weakly vascularized regions can receive sub-therapeutic drug exposure, and drug abundance can decrease sharply with distance from functional vessels, creating spatial niches in which residual cells survive treatment and potentially drive relapse [1–5]. Measured penetration distances are short: doxorubicin fluorescence in solid tumours declines steeply within tens of micrometres of a vessel, with few cells exposed beyond about 100µm [6], and comparable limits have been reported for other cytotoxic classes [7]. Although precision oncology has improved patient treatment based on molecular features [8], spatial determinants of drug accessibility remain difficult to integrate into treatment design, and many patients still receive regimens that do not fully account for the complexity of their disease [9].

Spatial transcriptomics (ST) provides molecular profiles while preserving tissue organization, making it possible to characterize the spatial arrangement of tumour cells, stromal regions and vasculature-related structures [10]. However, ST analysis is a destructive assay that only provides static snapshots of tissue composition and organization, limiting its use for studying how spatially structured tissues dynamically respond to treatment.

Agent-based models (ABM) represent tissues at single-cell resolution while explicitly tracking cell behaviour in space and time. This makes them well suited to extend the static information provided by ST with a temporal dimension that is currently inaccessible in patients. Tools such as PhysiBoSS further combine this spatial cell-based representation with intracellular Boolean models, enabling multiscale simulations informed by molecular data [11–14]. Two gaps limit the use of such models for questions about drug accessibility. First, most cancer ABM studies still rely on simplified or manually defined tissue architectures, and so cannot incorporate the spatial organisation measured in real samples [15–17]. Second, and less often stated, there is no shared reference against which a simulated penetration result can be interpreted. A reported distance between a vessel and the surviving tumour front is not meaningful on its own: it depends jointly on the transport parameters, on the geometry of the source, on the size of the computational domain and on the intracellular sensitivity of the simulated cells. Without a controlled baseline, a simulation cannot be said to behave as expected, nor compared with the same experiment run on a different platform. Community efforts towards open benchmarking of cell-based models have made the absence of such reference cases explicit [18].

The second gap motivates the design of this study. In a tissue-derived simulation, surviving cells sit at some distance from the nearest vessel, but whether that distance reflects limited transport, limited intracellular sensitivity or simply the size of the domain around each source cannot be read from the simulation itself. In a measured tissue these factors act together and cannot be varied one at a time: sources are unevenly spaced and their exposure fields overlap, how far the drug reaches from each of them is set jointly by its concentration, its diffusion and its decay, ECM restricts where cells can reside, and cells of different sensitivity are intermixed. No measured drug distribution is available for this tissue block against which a simulated penetration distance could be checked, and published penetration measurements were not made under the conditions simulated here. The comparison therefore has to be built inside the model, with the same drug, the same cells and the same readout, in configurations where each of these factors is fixed by design.

That penetration distance depends on geometry and scale, not only on transport parameters, is a classical result. Krogh’s tissue cylinder related capillary spacing to the oxygen pressure needed to supply the intervening tissue [19], Thomlinson and Gray applied the same reasoning to tumour cords with necrotic centres [20], and Thiele reduced reactant penetration into a catalyst particle to a single ratio of reaction to diffusion [21]. Such criteria have been applied to antibody and small-molecule penetration into tumours [22, 23] and to doxorubicin delivery in tumour cords [24], and cell-resolved simulations have examined how tissue architecture shapes penetration [25]. These analyses assume an idealised geometry or keep a measured one fixed, as in oxygen delivery by tumour microvascular networks [26]. To our knowledge, none has been used as a shared baseline for simulations initialised from spatial transcriptomics, in which each cell responds through its own intracellular model and treatment reshapes the tissue.

Here we address both gaps: we define a set of controlled geometric reference simulations representing planar, radial and isotropic exposure motifs, in each of which source geometry, source number and domain size are fixed by design, and we summarise their outcome with a single distance-based readout. The three motifs are the slab, the cylinder and the sphere of that classical analysis (here the Prism, Cylinder and Sphere references), the Cylinder being Krogh’s geometry with the vessel on its axis. These configurations are fully specified and reproducible from the deposited parameter files, which makes them usable as implementation checks and as a common axis for comparing models. We then provide PhysiSpatial, an automated workflow that converts ST-derived tissue information into simulation-ready inputs for PhysiBoSS, including tissue annotations, vascular organisation and transcriptomics-informed intracellular Boolean model variants, so that sample-derived architecture can be placed on that same axis (Fig. 1). The analysis then proceeds in steps, each adding realism without giving up the control of the previous one: the transcriptomics-informed tissue model, the drug response of a vessel-centred cylindrical reference, the same reference at tissue scale, and the measured tissue. Finally, we use the combination to identify the conditions under which tissue-derived architecture behaves like the idealised vessel-centred expectation and the conditions under which it does not.

**Figure 1.**
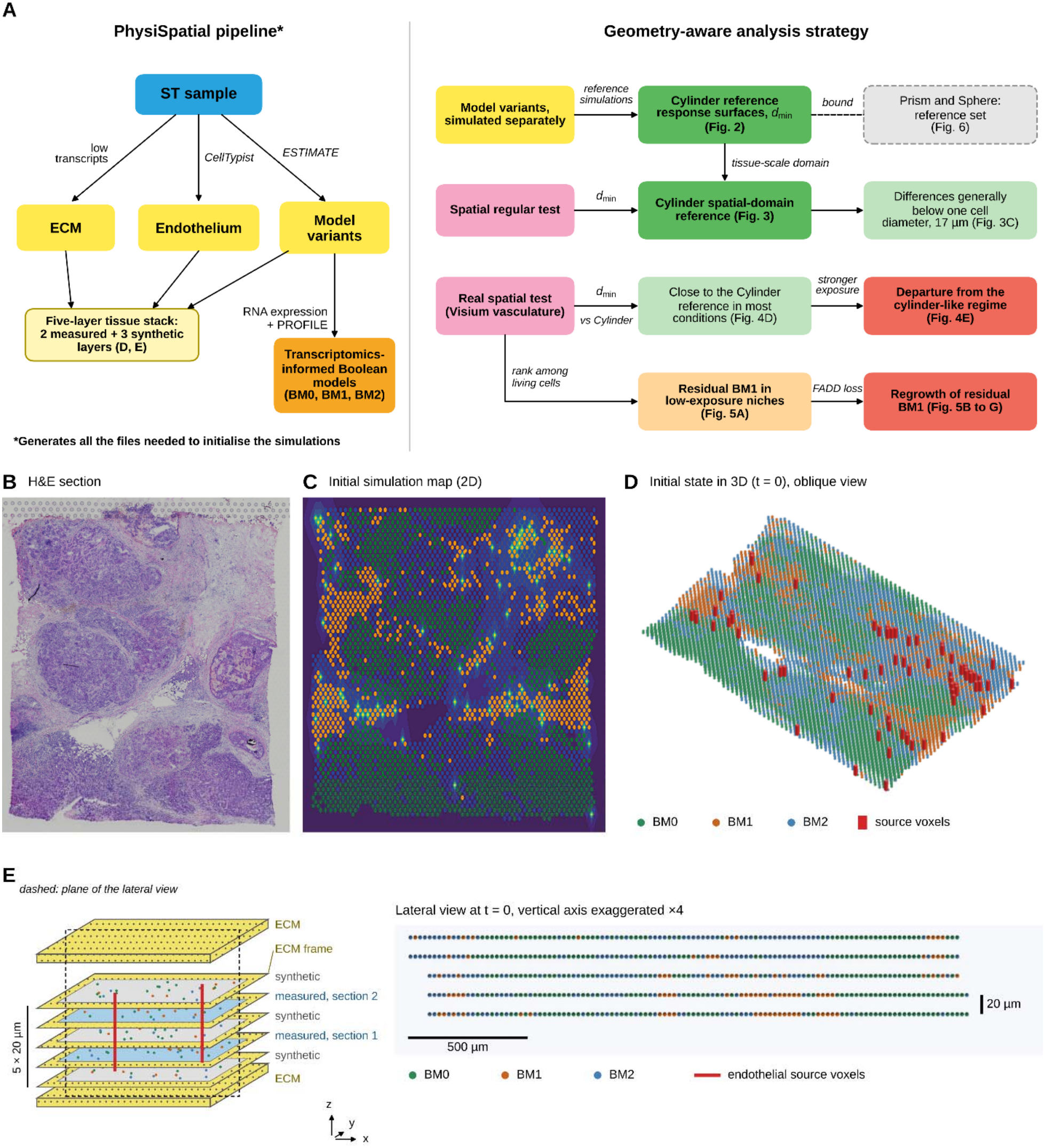
PhysiSpatial workflow and tissue-derived simulation setup. (A) Conceptual overview of the PhysiSpatial pipeline and the geometry-aware analysis strategy used to connect spatial transcriptomics-derived simulation inputs with controlled geometric reference simulations. (B) H&E-stained histological section of the breast cancer spatial transcriptomics sample. (C) Initial PhysiBoSS representation of the corresponding tissue architecture, including tumour-associated simulation groups, ECM regions and endothelial drug-source locations. (D) Initial state (t = 0) of the tissue-derived simulation in an oblique three-dimensional view. (E) Left, construction of the tissue along z (schematic): the two measured sections are interleaved with three synthetic layers, one 20 µm voxel level each, with ECM in the levels below and above, and endothelial source voxels cross the five levels. Right, lateral view of the initial state, with the vertical axis exaggerated four-fold. Only cell-centre heights are scaled, not cell size, so the white bands between levels result from the exaggeration and are not gaps in the tissue. Supplementary Movies 1 and 2 show both views over the whole simulation for the replicate of Fig. 5E to G.

This work builds on, and should be distinguished from, previous PhysiBoSS studies from our group and others. PhysiBoSS established the coupling between PhysiCell agent dynamics and MaBoSS intracellular models and demonstrated it on a spheroid exposed to drug sources at the domain boundaries [12, 13]. Subsequent work examined schedule-dependent combination effects in the same framework [14]. Neither addressed the generation of simulation inputs from measured tissue, nor the problem of interpreting a penetration distance against a controlled baseline, which are the two contributions of the present study. We develop both on a single public tissue block, which is sufficient to establish the reference framework and to demonstrate the pipeline end to end.

## Methods

### Generation of ST-derived simulation inputs

#### Spatial transcriptomics preprocessing and tissue annotation

Spatial transcriptomics analysis was performed on two adjacent sections (Block A, Sections 1 and 2) from the same publicly available 10x Genomics Visium breast cancer tissue block [27, 28]. The two sections originate from a single donor and were used as a methodological proof of concept rather than as independent biological samples or a validation cohort. All analyses were carried out in Python using Scanpy v1.11.1 [29]. Spots with low transcript abundance were excluded from the main clustering analysis and treated separately as ECM-dominant regions. For the remaining spots, principal component analysis, neighbourhood graph construction and Leiden clustering were used to capture the main transcriptional structure of the tissue.

Endothelial-enriched spots were identified with CellTypist v1.3.0 using an endothelial reference model [30] and were mapped to blood vessel regions, representing local sources of oxygen, nutrients and drug delivery in the simulations. To complement this annotation with a functional description of the microenvironment, stromal and immune infiltration scores were computed for each spot using ESTIMATE [31]. K-means clustering of these ESTIMATE-derived scores defined three tumour-associated simulation groups. Silhouette, Elbow and Gap statistic methods for cluster optimization supported solutions with between two and four clusters; within that range, three clusters were chosen as a design decision on the resolution of the tissue representation. These groups were operational model classes used to parameterize the simulations and were not interpreted as validated tumour cell types or clinical subtypes. Each spot was ultimately assigned to one of five simulation classes: ECM, blood vessel or one of the three tumour-associated groups.

#### Transcriptomics-informed Boolean model parameterization

For the intracellular layer, we used the Fumiã Boolean model [32], a curated regulatory network of cancer signalling. The analysis focused on the phenotypic outputs most relevant to the tumour simulations, namely proliferation and apoptosis. PROFILE [33] was applied to the mean expression profile of each ST-derived tumour-associated group to constrain Boolean-model parameters, including initial node states and transition rates. This generated three transcriptomics-informed variants, denoted BM0, BM1 and BM2. They represent group-level model configurations and should not be interpreted as independently validated cell types or patient-specific models. Although PROFILE supports additional omics layers, including mutations, copy-number alterations and proteomics, parameterization was restricted to transcriptomic constraints. The three variants were analysed independently with MaBoSS 2.6.3 (Supplementary Figs. S1–S3).

#### Synthetic layers and the effective dimensionality of the tissue model

Three synthetic layers were generated from the two measured sections to populate unmeasured positions along the z axis. For each spot, the frequency of simulation classes among its immediate neighbours was computed and a class was sampled from this empirical local distribution. The measured and synthetic layers were then interleaved, with the two real sections bracketed by the three synthetic layers. Adjacent Visium sections were separated by approximately 20µm along the z axis. The five layers occupy five voxel levels of 20 µm (about 100 µm) of the 280 µm simulation domain in z, and the voxel levels below and above them are filled with ECM, which keeps the cells within the stack (Simulation configurations). We state the limits of this construction explicitly, because they determine how the results should be read. The procedure preserves local class frequencies but does not recover the true unmeasured histology between sections; the synthetic layers are not additional biological samples or independent replicates; and the z direction therefore carries no measured information. The resulting configuration is best understood as quasi-two-dimensional, and the analyses below are carried out in the plane of the tissue; the stack exists to give the diffusion solver a physically sensible slab rather than to represent three-dimensional tissue structure.

#### Automated PhysiSpatial pipeline

All preprocessing, annotation, model-variant assignment, synthetic layer generation and Boolean-model parameterization steps were integrated into an automated workflow called PhysiSpatial, available on GitHub [34]. The pipeline converts ST samples into simulation-ready PhysiBoSS inputs in a reproducible and modular manner, including tissue maps and transcriptomics-informed intracellular models (Fig. 1).

### Simulation design

#### PhysiBoSS simulation framework

Spatial multiscale simulations were performed with PhysiBoSS [13], which couples PhysiCell-based agent dynamics with MaBoSS intracellular Boolean modelling [35, 36]. In this framework, extracellular substrate concentrations are passed to the Boolean model as inputs, and Boolean outputs feed back into the agent-based layer by modifying cell behaviour. Multiscale spatial simulations were run with PhysiBoSS v2.2.3, which integrates PhysiCell v1.14.2 and MaBoSS v2.5.6.

#### The simulated treatment

Throughout this work, treatment is represented as a diffusible pro-apoptotic input that enters the intracellular layer through the TNF-receptor branch of the Fumiã network and is parameterised to reduce proliferation and increase apoptosis across the three model variants (Supplementary Fig. S3). We use this generic input, rather than a named agent, because the aim is to characterise transport geometry rather than the pharmacology of a specific compound. Its transport properties are those of a small molecule: the explored diffusion coefficients, 500-3000µm²/min (approximately 0.8-5 × 10⁻⁷ cm²/s), lie in the reported range for small molecules in tumour interstitium and are roughly an order of magnitude higher than would be appropriate for a protein therapeutic. The drug decays at a first-order rate of 0.1 min⁻¹ throughout the domain and enters cells by passive exchange only, without active uptake, so that its characteristic decay length, √(*D*/λ), ranges from 71 µm at *D* = 500 µm²/min to 173 µm at *D* = 3000 µm²/min; together with the source concentration, this length sets how far drug action can reach from a source. At each update of the Boolean model, the intracellular drug concentration activates the TNF-receptor input of a cell with a probability given by a Hill function with half-maximal concentration 10⁻⁷, in the units of *C*, and coefficient 2. The input is not a cytokine simulation and should not be read as one.

Each simulation began with an untreated growth phase, after which the drug sources were switched on (at 30,000 min in the Real spatial test) and held at constant concentration as Dirichlet nodes until the end of the simulation; the onset of treatment is visible where the growth curves separate in Fig. 4B. This is a deliberate idealisation: it isolates the geometry of transport from pharmacokinetics, at the cost of representing no realistic dosing regimen. The distances reported here should therefore be read as upper bounds on penetration relative to any intermittent schedule.

#### Simulation configurations

To study how effective drug accessibility depends on tissue geometry, we designed simulation configurations of increasing spatial complexity. All simulations were performed under normoxic conditions to avoid confounding effects of hypoxia on cell behaviour and treatment response. Simulations were set to run for 300,000 simulated minutes (160,000 in the FADD-loss set); most ended earlier, at different times, when they reached the time limit of the computing queue, and the state analysed in each run is defined below. On one computing node of MareNostrum 5, a typical run took 30 to 36 h for the Prism reference, 42 to 48 h for the Cylinder reference and from 48 h to 10 days for the Sphere reference. Every configuration included the three transcriptomics-informed model variants BM0, BM1 and BM2, except the Cylinder spatial-domain reference, which was simulated for BM0 only. We explored five drug diffusion coefficients (500, 1000, 1250, 2000 and 3000µm²/min); concentration ranges were adapted to each geometry to identify non-zero steady states with surviving cells. The complete geometric and pharmacological parameterization is summarized in Supplementary Table S1. In the Cylinder reference the source is a single vertical column of 10 source voxels sharing one in-plane position, so that it represents one vessel. Its runs keep both the cell positions and the number of cells in each state over time: the response surfaces of the Cylinder reference (Fig. 2) show *d*_min_ measured from cell positions, and the counts give the count-derived distance used to compare the three references (below). The response surfaces comprise 195 simulations of the Cylinder reference, 223 of the Prism and 132 of the Sphere reference.

**Figure 2.**
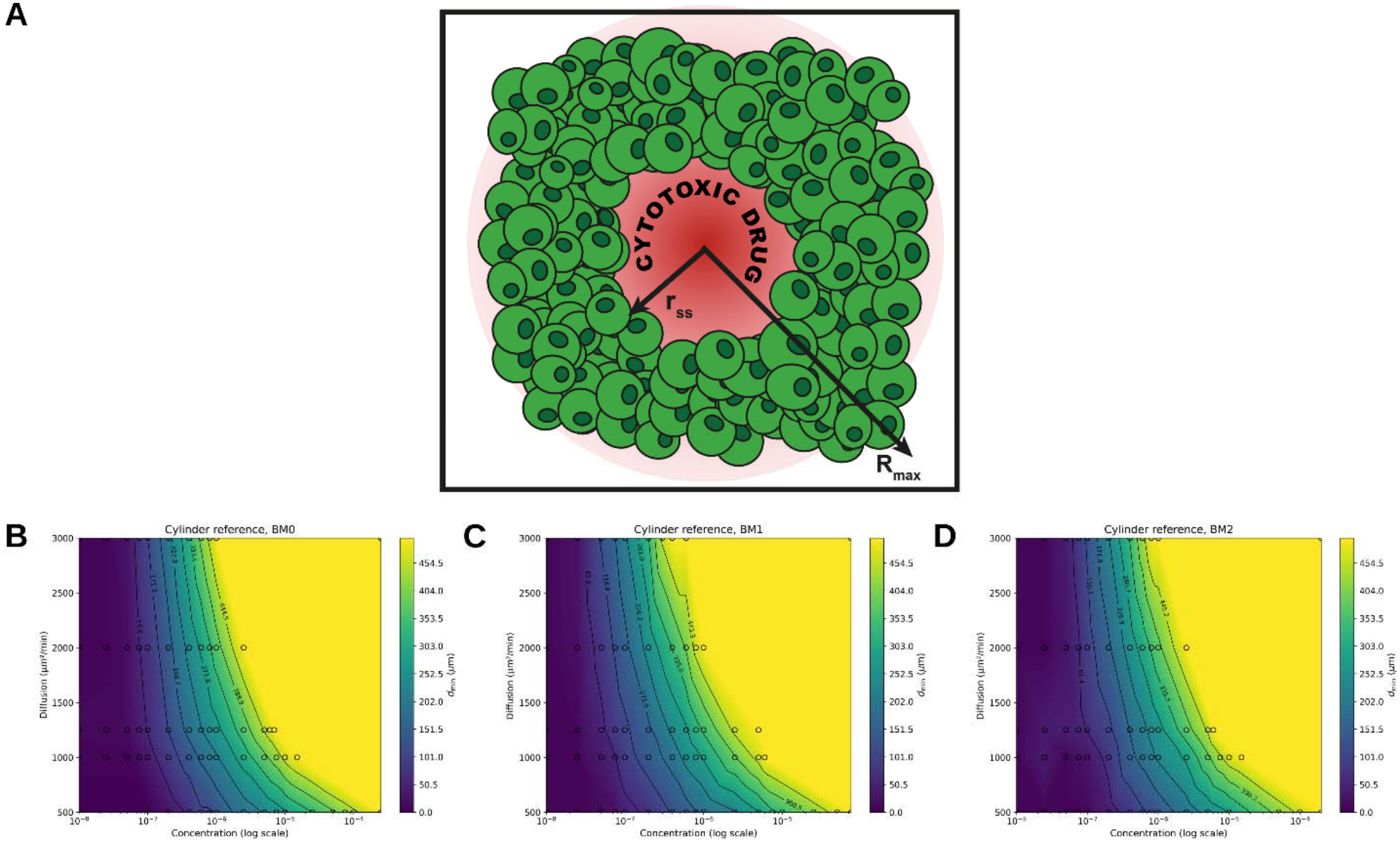
Cylinder reference and its response surfaces. (A) Cylinder reference, representing radial exposure around a central source, used as the main vessel-centred reference. (B to D) Response surfaces of the Cylinder reference, summarised as the minimum effective distance *d*_min_ measured from cell positions, for the three transcriptomics-informed model variants (B, BM0; C, BM1; D, BM2) across drug concentration (model units) and diffusion coefficient (µm²/min). In these densely packed simulations, higher penetration distances correspond to fewer surviving cells, whereas lower penetration distances indicate larger residual populations closer to the drug source.

The controlled geometric references comprise four configurations representing simple transport regimes (Fig. 6). The Prism reference captures quasi-one-dimensional exposure, with cells seeded opposite a planar drug source. The Cylinder reference captures vessel-centred quasi-two-dimensional exposure, with cells arranged around a central source. The Sphere reference represents isotropic three-dimensional exposure, with a central spheroid surrounded by drug sources at the domain boundaries, following the general setup used in PhysiBoSS [13]. The Cylinder spatial-domain reference preserves the same source-centred cylindrical symmetry as the Cylinder reference but is embedded in the ST-derived domain dimensions, with a source column and a cell slab of five voxel levels, providing a bridge between idealized and tissue-scale simulations (Fig. 3).

**Figure 3.**
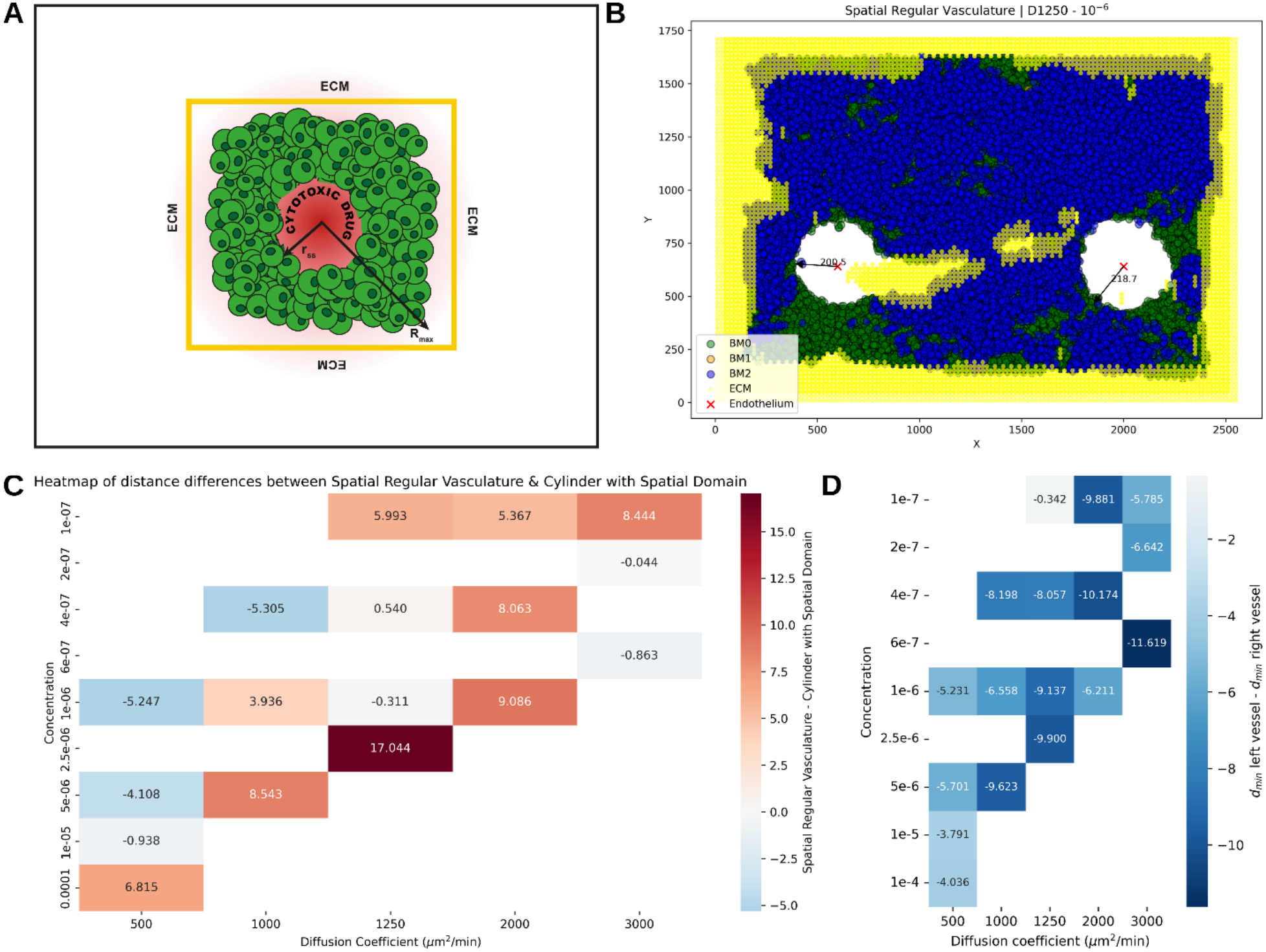
Tissue-scale bridge between the Cylinder reference and the Spatial regular test. (A) The Cylinder spatial-domain test preserves source-centred cylindrical exposure while embedding it in the larger computational box used for tissue-scale simulations. (B) Representative final state of the Spatial regular test with two regularly spaced source columns. (C) Heatmap comparing the mean effective distance of the two vessel-centred regions in the Spatial regular test with the corresponding Cylinder spatial-domain reference. Most differences remain below one cell diameter once domain scale is controlled for. (D) Heatmap comparing the left and right vessel-centred regions in the Spatial regular test, computed as Δd_min_ = d_min,left_ − d_min,right_. Negative values indicate shorter effective distances around the left source. In (C) and (D), blank cells are combinations that were not simulated.

**Figure 4.**
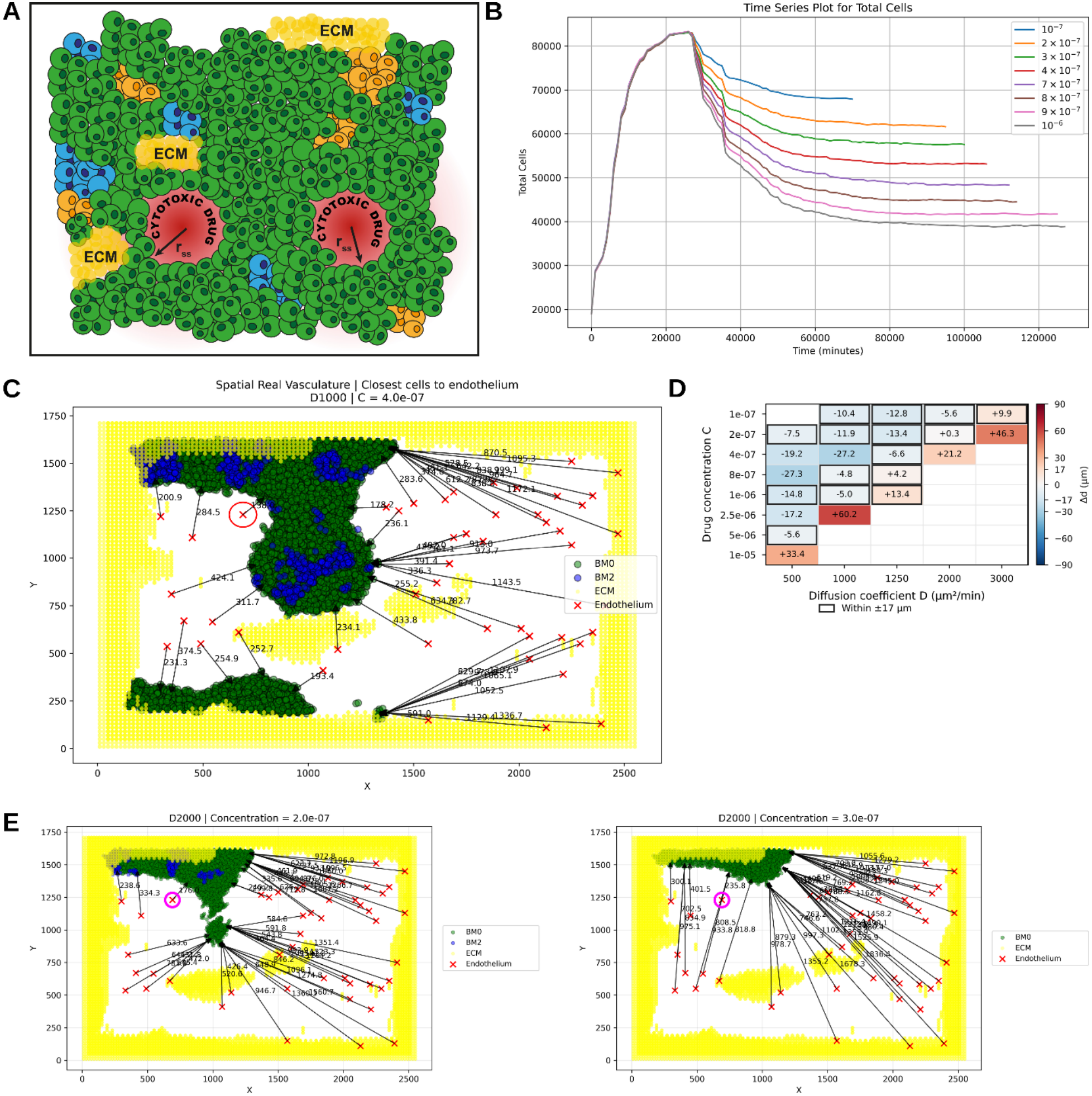
Real spatial test using endothelial positions inferred from spatial transcriptomics. (A) Initial tissue-derived setup with heterogeneous endothelial source locations. (B) Representative growth curves for D = 1250 µm²/min showing convergence to distinct non-zero steady states across drug concentrations. (C) Representative niche-level distance analysis highlighting the shortest effective distance between endothelial sources and surviving cells (D = 1000 µm²/min, C = 4 × 10⁻□); the circle marks the region that sets d_min_. (D) Heatmap comparing the minimum effective distance measured in the Real spatial test (from the region that sets it, with its 20 nearest living BM0 and BM2 cells) with the corresponding cylindrical reference (mean of BM0 and BM2), computed as Δd_min_ = d_min,spatial_ − d_min,cylinder_. Boxed cells differ by less than one cell diameter (17 µm). (E) Representative shift in effective geometry at fixed diffusion under stronger exposure, (D = 2000 µm²/min; C = 2 × 10⁻□□, left, and 3 × 10⁻□□, right, a concentration not among those analysed), where the surviving tissue becomes more spatially contracted.

**Figure 5.**
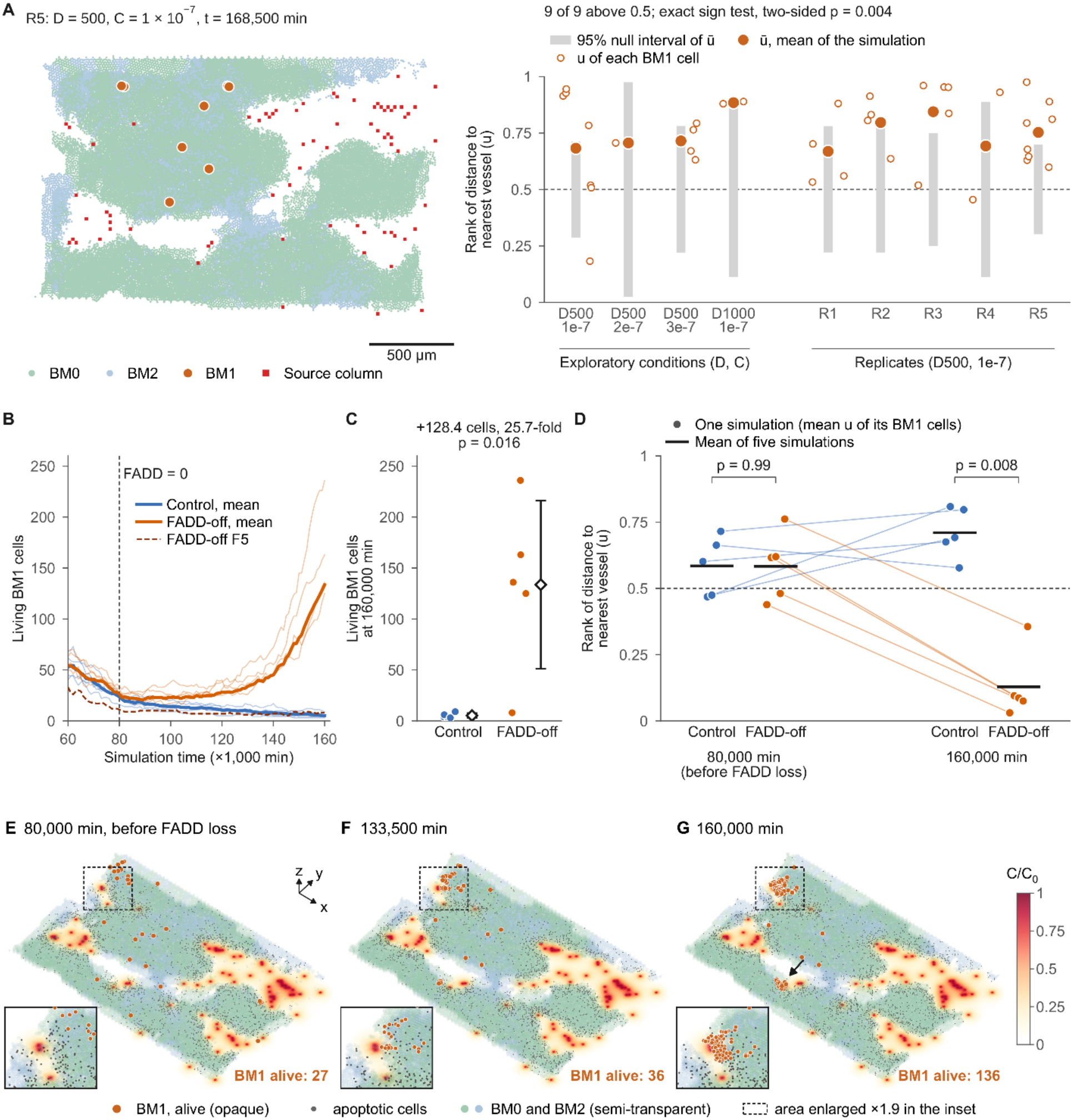
Replicate-level analysis of residual BM1 localisation and regrowth following FADD loss. (A) Residual BM1 cells lie farther from the vasculature than the other surviving cells of their simulation. Left, XY map of replicate R5 (D = 500, C = 10⁻⁷, 168,500 minutes), the replicate with the median ū: surviving cells by model variant (BM0, green; BM2, blue), BM1 cells (orange) and the 72 endothelial source columns (red). Right, for each simulation with surviving BM1 cells (four exploratory conditions and five replicates, R1 to R5): u of each BM1 cell (open circles), their mean ū (filled circles) and the central 95% interval of ū for the same number of randomly drawn cells (grey bars). u is the rank of a cell’s in-plane distance to the nearest of the 48 vascular-region centroids among all surviving cells of its simulation, scaled from 0 (nearest) to 1 (farthest); 0.5 is expected by chance. ū exceeded 0.5 in all nine simulations (exact sign test, two-sided p = 0.004; replicates alone, one-sided p = 0.031). (B) Living BM1 cells in five control and five FADD-off simulations. Thin lines, simulations; thick lines, group means; dashed line, F5, the FADD-off simulation that did not expand. FADD was set to 0 at 80,000 minutes (dashed vertical line). (C) Living BM1 cells at 160,000 minutes, with group mean ± SD (+128.4 cells, 25.7-fold; p = 0.016). (D) Mean u of the BM1 cells of each simulation at 80,000 minutes, before FADD loss, and at 160,000 minutes. Lines join the same simulation; bars, group means. The groups did not differ before the perturbation (0.58 and 0.58; p = 0.99). Afterwards, FADD-off BM1 cells lay closer to the vessels (0.13 against 0.71; p = 0.008, the smallest attainable), with all five FADD-off simulations below 0.5 and all five controls above it. p values in (C) and (D), exact two-sided permutation tests over the 252 possible allocations. (E to G) Oblique 3D views of one FADD-off replicate at 80,000 (E; before FADD loss), 133,500 (F) and 160,000 minutes (G). Living BM1 cells are opaque, BM0 and BM2 semi-transparent, apoptotic cells dark, and the drug field is shown as C/C0. Insets enlarge the largest BM1 group 1.9-fold; the arrow in (G) marks a second group.

**Figure 6.**
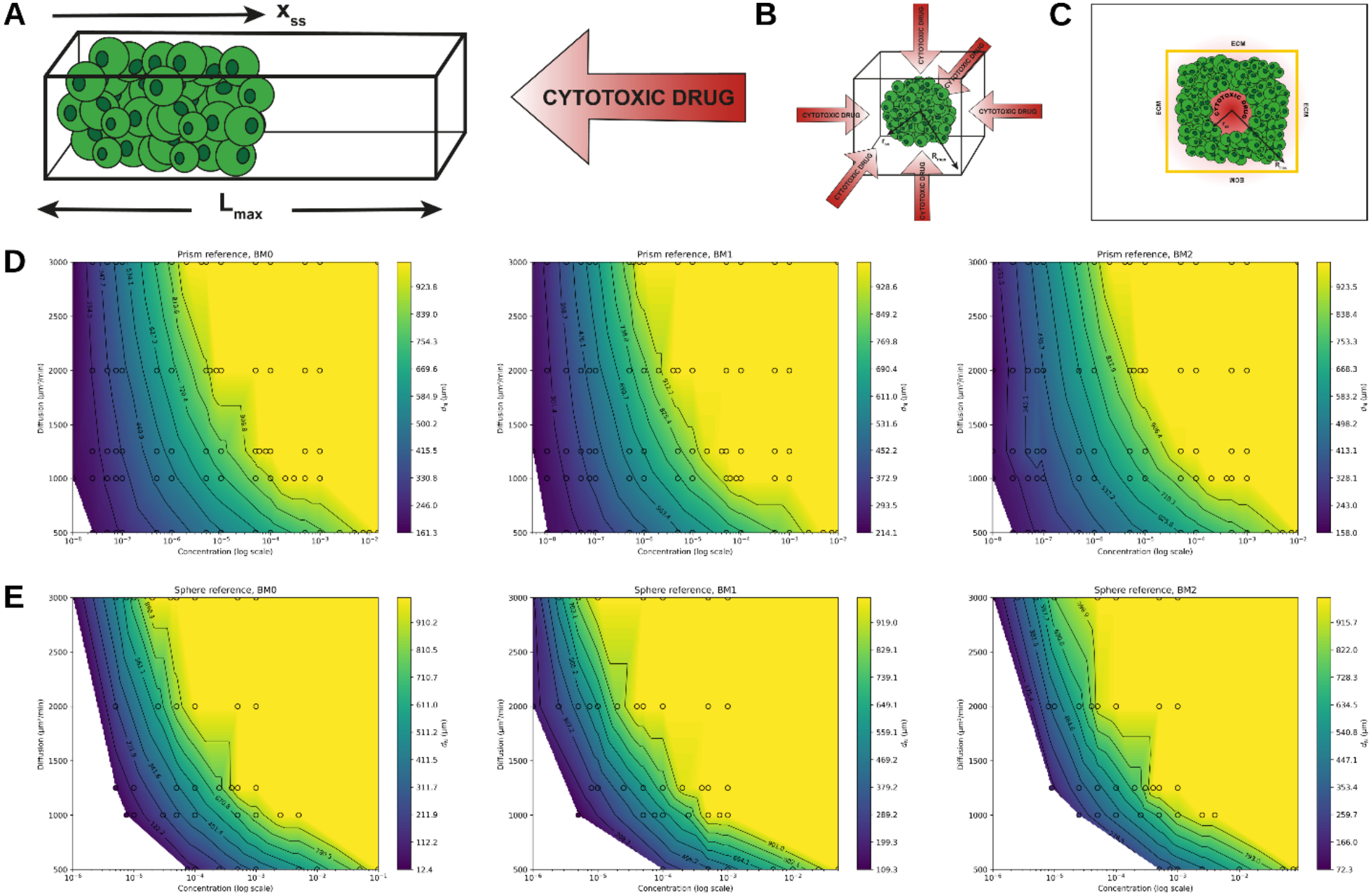
Reference set for cell-based drug transport. (A) Prism reference, representing quasi-one-dimensional planar exposure from a boundary source. (B) Sphere reference, representing three-dimensional exposure from external drug sources toward a central tumour mass. (C) The Cylinder spatial-domain test preserves source-centred cylindrical exposure while embedding it in the larger computational box used for tissue-scale simulations. (D, E) Response surfaces of the Prism (D) and Sphere (E) references, summarised as the count-derived distance d_N_, for the three transcriptomics-informed model variants (from left to right, BM0, BM1 and BM2) across drug concentration (model units) and diffusion coefficient (µm²/min).

Two additional configurations were simulated directly in the tissue-derived domain. In the Spatial regular test, the tissue dimensions, cell distribution and ECM architecture were preserved, while the vascular layout was simplified to two idealized cylindrical endothelial source columns, each represented by five Dirichlet source voxels (10 source voxels in total). In the Real spatial test, the endothelial annotations inferred from the ST data defined 48 endothelial source regions, represented computationally by 360 Dirichlet source voxels in 72 vertical columns; a region is a group of columns less than 50 µm apart (38 regions of one column, four of two, two of three, three of four and one of eight). Thus, an endothelial source region can comprise multiple source voxels; both the *d*_min_ calculation and the niche-level vessel-centred analyses below refer to the 48 endothelial source regions.

All configurations are three-dimensional and time-resolved. The drug field is solved on 20 µm voxels with no-flux conditions at the domain faces, so that the drug leaves the system only by decay. Tumour cells are off-lattice agents: they divide while the Proliferation output of their Boolean model is active, at a rate reduced by mechanical pressure, die at a rate that rises fifty-fold when its Apoptosis output is active, are displaced by contact with their neighbours and have a slow random motility (0.1 µm/min, persistence time 1 min). Apoptotic cells shrink and are removed from the simulation at the end of a fixed apoptotic phase of 516 min, which frees the space they occupied. In the tissue-derived configurations the cells occupy a slab of five voxel levels and are confined to it by ECM placed by design: ECM fills the voxel levels below and above the slab and forms a frame along the whole in-plane perimeter of the tissue, in addition to the ECM regions derived from the spot annotations (in the Real spatial test, a frame at least two voxels wide and 109,682 ECM voxels in total). This ECM keeps the cells from leaving the slab and the domain. Initial tumour cells lie at least 100 µm, and source columns at least 110 µm, from the domain faces, and no source lies beyond the frame, so cells near the border receive drug from the inside only. The cylinder configurations are enclosed in the same way, by ECM levels below and above the cell slab and a frame one voxel thick.

ECM regions were implemented as non-motile obstacles that exerted short-range mechanical repulsion on tumour cells, preventing cells from entering ECM-occupied regions. The ECM did not modify the drug diffusion coefficient and was not implemented as a drug source, sink or reservoir [17, 37] (Fig. 1B,C and Fig. 4A). It follows by construction that ECM cannot alter drug transport in this model: any ECM-associated effect reported below arises from mechanical exclusion, that is, from where cells are permitted to reside, and is not evidence for ECM-dependent drug transport.

### Steady state and distance readouts

#### Steady-state definition

For the controlled geometric references, the combination of constrained boundary conditions and bounded growth supports the existence of a non-zero steady-state regime. This makes it possible to compare drug availability across geometries using a common distance-based readout. In all figures, steady states are therefore expressed in units of distance (µm) rather than cell number, since distance provides a more interpretable scale across different geometries and facilitates comparison with ST-derived simulations. Two rules define the state analysed in a run. For the count-derived distances (below), the steady-state value is the mean over the last 25 saved states (Cylinder reference) or the last 30 (Prism and Sphere references), one state being saved every 1000 min. A run is accepted as stationary when (i) the standard deviation over that window is below a threshold set for each configuration, 12 µm (Cylinder), 10 µm (Prism) or 3% of the mean (Sphere, cells that are not apoptotic), and (ii) the change in d_N_ across the window, estimated by a least-squares line against the actual output times, is smaller than 17 µm (one cell diameter) in absolute value; other runs are discarded. This is a pragmatic criterion, as it is a balance sustained by a bounded domain under a constant source. Position-based analyses (the Cylinder reference, the Cylinder spatial-domain reference, the Spatial regular test and the Real spatial test) were performed on a single saved state per run. The fifth-from-last state was used, 2000 to 4000 min before the final one depending on the output interval, except for the replicate runs of the Real spatial test, which were analysed at their final state. Because simulations ended at different times, the analysed time point varied across runs, from 97,000 to 268,500 min overall.

The simulated growth curves were grouped into three qualitative regimes: 1, a drug-overtaking regime, where drug exposure was sufficient to eradicate the population of cells; 2, a stable coexistence regime, where proliferation and cytotoxicity balanced at a non-zero steady state; and 3, a cells-overtaking regime, where drug exposure was insufficient and the population continued expanding until space constraints were reached. These regimes provided the working framework to identify concentration and diffusion ranges that lead to a non-zero steady state in which penetration could be meaningfully compared.

#### Minimum effective distance

To compare responses across geometries, concentrations and diffusion coefficients, we defined the minimum effective distance, *d*_min_, as an outcome-based estimate of the nearest surviving tumour-cell front at steady state while reducing sensitivity to isolated stochastic survivors. It is measured from cell positions. Let *S* denote the set of source regions of a configuration, each represented by the in-plane centroid of its source columns, and *L* the set of living tumour-cell positions in the analysed state. Distances are Euclidean distances in the plane of the tissue (*x*, *y*): the configurations are quasi-two-dimensional and the source columns span the cell slab along *z*, so the vertical coordinate is not used.

For each source region *s* ∈ *S*, let *N*_20_(*s*) be the set of its 20 nearest living tumour cells at steady state. We define *d*_20_(*s*) = (1/|*N*_20_(*s*)|) Σ ‖*x* − *s*‖ over *x* ∈ *N*_20_(*s*), and then *d*_min_ = min over *s* ∈ *S* of *d*_20_(*s*).

Thus, the “minimum” in *d*_min_ is taken across source regions, whereas the local surviving-cell front around each source region is estimated from the mean distance to its 20 nearest living tumour cells rather than from a single closest cell. This reduces sensitivity to stochastic effects, such as an isolated surviving cell that has not yet undergone cell death. At steady state, surviving-cell boundaries were generally well defined and spatially stable, and the 20-cell mean provided a robust local estimate of their position. If fewer than 20 living tumour cells are present, all available living tumour cells are used. All living tumour cells enter the ranking, whatever their model variant and whichever source they lie closest to. The metric reflects both extracellular transport and model-variant-specific drug response and is therefore interpreted as effective accessibility rather than as a direct measurement of local drug concentration. A smaller *d*_min_ indicates that viable cells remain close to at least one source region, consistent with limited effective penetration or reduced cytotoxic impact; a larger *d*_min_ indicates that drug action extends further from the source.

In the Real spatial test *S* comprises the 48 endothelial regions. In the Spatial regular test it comprises the two source columns, whose distances are also reported separately, and each cylinder configuration has a single source column.

Two values of *d*_min_ are taken to agree when they differ by less than one cell diameter, 17 µm (the cell volume of the model, 2494 µm³, corresponds to a sphere 16.8 µm across). As a sensitivity analysis, each comparison was repeated with the cells ranked 21 to 40 in place of the 20 nearest, a variant that discards the cells closest to the source (Supplementary Table S3). Run-to-run variation was measured in five replicate simulations of the Real spatial test at *D* = 500 µm²/min and *C* = 10⁻⁷ (four distinct random seeds): *d*_min_ was 14.3 ± 1.5 µm (mean ± standard deviation) with the 20 nearest cells and 25.4 ± 1.9 µm with ranks 21 to 40, that is, about 2 µm with either window and well below the tolerance. Within a run, *d*_min_ of the Cylinder reference varied with a median standard deviation of 1.5 µm over its last five saved states (120 runs, BM0 and BM2).

As a caveat on comparability, *d*_min_ is a minimum over source regions, and its expected value therefore decreases with the number of source regions for purely statistical reasons, independently of geometry or biology. The configurations used here differ substantially in this respect (one source column in the cylinder configurations, two in the Spatial regular test and 48 regions in the Real spatial test; the numbers of active source voxels are given in Supplementary Table S1). In the Real spatial test, however, the minimum fell on the same region in all 27 conditions analysed, a single column of five source voxels (Results), so the comparison with the Cylinder reference is in practice one between that column and the single column of ten source voxels of the reference.

In the Real spatial test and in the Spatial regular test *d*_min_ is computed over all living tumour cells, whereas each cylinder run contains a single model variant. BM1 is almost absent from the analysed states of the Real spatial test (three living BM1 cells in the 27 conditions together), and the 20 cells nearest to the region that sets *d*_min_ were all BM0 in 16 of the 23 conditions with an exact reference and at least 14 of 20 in the others. For the comparison with the Cylinder reference (Fig. 4D), the tissue value is therefore measured from the region that sets d_min_, with its 20 nearest living BM0 and BM2 cells, and compared with the mean of the BM0 and BM2 Cylinder references at the same diffusion coefficient and concentration; the difference is written Δd_min_ = d_min_(tissue) − d_min_(reference). Only conditions in which the reference was simulated at the concentration of the tissue run are compared (23 of 27).

#### Count-derived distance

For the Prism and Sphere references, and for the Cylinder reference when the three references are compared, distances were computed from the number of cells in each state. In these runs the steady-state number of living cells, *N*, was converted into a distance by assuming that the surviving cells fill the domain compactly beyond a death front, *d_N_*, that is a monotonic function of the cell count and says how much of the population is lost, not where the surviving cells are. It is used for the response landscapes of the Prism and Sphere references (Fig. 6) and for the comparison of the three references, and it is kept distinct from *d*_min_ throughout. In the same Cylinder runs, d_N_ lies a median of 48 µm above d_min_ (121 runs). *d_N_* and *d*_min_ are different estimators, and Table 1 states which one each analysis uses.

**Table 1.** Distance estimators and definitions used in each analysis. *d*_min_, minimum effective distance from cell positions; *d_N_*, count-derived distance; *d*_20_, mean in-plane distance from one source region to its 20 nearest living tumour cells.

| **Analysis** | **Configurations** | **Estimator** | **Measured from** | **Cells** | **State analysed** |
|---|---|---|---|---|---|
| Response landscapes (Fig. 6) and comparison of the three references | Prism and Sphere references; Cylinder reference in the comparison of the three | *d<sub>N</sub>* | cell counts | living cells of the single variant of each run | mean of the last 30 saved states |
| Response surfaces and Cylinder test (Fig. 2) | Cylinder reference | *d*<sub>min</sub> | axis of the source column | living cells of the single variant of each run | steady state saved state |
| Scale and regular vasculature (Fig. 3) | Spatial regular test against Cylinder spatial-domain reference | *d*<sub>20</sub> of each source column and their mean, against *d*<sub>min</sub> | corner of each source column | all living tumour cells (regular test); BM0 (reference) | steady state saved state |
| Measured tissue (Fig. 4D) | Real spatial test against Cylinder reference, mean of BM0 and BM2 | d<sub>20</sub> of the region that sets d<sub>min</sub> | centroid of that region (tissue); axis source column (reference) | living BM0 and BM2 cells (tissue); single variant (reference) | steady state saved state |
| Residual BM1 and FADD loss (Figs. 5A and 5D) | Real spatial test | rank u of the in-plane distance of each living BM1 cell to the nearest region centroid among all living tumour cells | region centroids | living BM1 cells, ranked among all living tumour cells | steady state saved state; 80,000 and 160,000 min (FADD loss) |

Replicate simulations of the Prism and Sphere references (BM0, 20 replicates per diffusion coefficient) showed low variability in the steady-state number of living cells (Supplementary Figs. S4 and S5).

### Residual BM1 cells and FADD loss

#### Residual-BM1 localisation and spatial null model

For each living BM1 cell, d is its in-plane distance to the nearest of the 48 region centroids, and u is the mid-rank of d among the distances of all living tumour cells of the same simulation divided by their number, u = (rank − 0.5)/N, so that the mean of u is 0.5 if BM1 cells are placed at random among the living cells. No reference radius is used. Because the BM1 cells of one simulation are survivors and their daughters, they are not independent, and the simulation is the unit of analysis: for each simulation with living BM1 cells, ū is the mean of u over its BM1 cells, and an exact sign test asks whether ū exceeds 0.5 in more simulations than expected by chance.

#### Scheduled FADD-loss perturbation and statistical comparison

Five independent Real spatial test simulations at D= 500 µm²/min and C= 10^−7^ were run as unperturbed controls, and five additional simulations were run with a scheduled intracellular perturbation. The FADD-off simulations were launched from t = 0, not branched from the controls. Two controls shared a random seed and four FADD-off simulations reused control seeds, but runs with the same seeds diverged (a control and a FADD-off simulation with the same seeds already differed at 500 min); they are counted as separate replicates. At 80,000 simulated minutes, every living BM1 cell in the perturbation group was assigned permanent FADD=0 and FADD mutated=1 states, which were inherited by daughter cells. The state saved at 80,000 min precedes this assignment. In the Fumiã network, FADD activates the Caspase8 apoptotic branch; setting FADD to zero therefore disables this modeled route to apoptosis [32]. Control and FADD-off simulations were compared at 160,000 minutes. Because the seed sets were not perfectly matched, the groups were treated as independent and the difference in mean living BM1 counts was evaluated using an exact two-sided permutation test over all 252 allocations of five observations per group. The position of BM1 cells was compared in the same way, using the per-replicate mean of u (Residual-BM1 localisation) at 80,000 and 160,000 minutes.

This is a deterministic, imposed perturbation applied simultaneously to the entire residual BM1 population. It is a sensitivity test of whether that population is capable of repopulating the tissue once its apoptotic route is removed. It is not a model of spontaneous mutation acquisition, and we do not treat it as one.

#### Use of large language models

Claude (Anthropic) was used to draft and edit the manuscript text and to write the analysis code with which several distances, figures and statistics reported here were recomputed and checked. The authors reviewed all text and code and take full responsibility for the content of the manuscript.

## Results

### Building transcriptomics-informed spatial models from Visium sections

We first constructed a 3D breast cancer tissue model from two consecutive Visium sections, complemented with three interleaved synthetic slides generated from the spatial data (see Methods). The resulting tissue preserves the main spatial features of the samples, including the distribution of mechanically inaccessible ECM regions, vascularization and the proportions of the three tumour-associated simulation groups represented by BM0, BM1 and BM2 (Fig. 1B,C and Fig. 4A). Each spot entered the model through one of five simulation classes, ECM, blood vessel or one of three tumour-associated groups obtained by k-means clustering of ESTIMATE scores, and the mean expression profile of each tumour-associated group was used by PROFILE to parameterise the intracellular Boolean model into the transcriptomics-informed variants BM0, BM1 and BM2 (Methods and Supplementary Figs. S1 to S3). The resulting model is three-dimensional and time-resolved: tumour cells proliferate, die and are displaced only locally within a slab five cell layers thick, the drug diffuses from the endothelial source voxels and decays, and the ECM excludes cells mechanically without hindering the drug (Methods).

### Drug response surfaces across concentration and diffusion

We then used the Cylinder reference, the vessel-centred configuration of the controlled geometric reference set described in Methods, to identify combinations of drug concentration and diffusion coefficients that yield non-zero steady states with surviving cells, in which proliferation and drug-induced death balance (growth regimes in Methods). For each model variant, we computed response surfaces over concentration and diffusion space, summarised here as the steady-state distance (Methods; Fig. 2). These surfaces show that increasing concentration and diffusion consistently shifts the system towards lower steady-state survival, and that the position of this transition depends on the variant: as seen in the Boolean simulations, BM1 was consistently the most sensitive model variant, whereas BM0 and BM2 required higher drug delivery conditions to reach comparable levels of cell death (Supplementary Figs. S1 to S3 and Fig. 2).

### A cylindrical reference makes the spatial signature of drug penetration interpretable

The response surfaces are expressed as a distance. What has to be interpreted in a spatial simulation is how far drug action reaches from a source, and the distance from a source to the surviving cells around it is the readout of that reach. In a tissue-derived simulation this distance cannot be read on its own, because drug sources are unevenly distributed and the exposure landscape becomes spatially heterogeneous: exposure fields overlap, ECM restricts where cells can reside and the model variants are intermixed. None of these irregularities is present in the Cylinder reference, which has a single source, a regular domain and one model variant at a time. There, the distance depends only on concentration, diffusion and the sensitivity of the variant, and can be read as effective penetration, because the geometry and the position of the drug sources are explicitly controlled. To compare these complex architectures with the controlled geometric references, we used the minimum effective distance, *d*_min_, defined as the minimum across source regions of the mean in-plane distance from each source region to its 20 nearest surviving tumour cells at steady state (see Methods). This metric is motivated by the idea that residual disease is most likely to persist in the least effectively treated regions of the tissue. If complete eradication of diseased cells is the goal, the most informative quantity is therefore the worst-case local drug accessibility.

We therefore developed a strategy to quantify that reach and to normalise it internally, as its difference from a controlled reference (Δ*d*_min_), from configurations whose geometry and source placement we control completely. Two elements are required: a readout that reduces the outcome of a simulation to a single distance, and a set of reference configurations against which that distance can be placed. A controlled reference is the appropriate standard because in it the drug, the cells and the readout are those of the tissue simulation, so that a difference between the two should come mainly from what the tissue adds or changes: several sources, ECM, mixed variants, a larger domain and a shorter source column. We stress at the outset that this is an internal consistency standard and not an external validation: agreement with the references indicates that a simulation behaves as its geometry, transport parameters and intracellular configuration imply, not that it reproduces drug distribution in real tissue.

Among the configurations of the reference set (Methods), the Cylinder reference is the most relevant reference for comparison with the spatial-domain experiments, as it approximates the radial drug exposure around a blood vessel. For this reason, it provides the main baseline for interpreting the behaviour observed in the subsequent spatial tests; the Prism and Sphere references are used at the end of the Results to bracket it. For each model variant and concentration-diffusion combination, we extracted the steady-state distance (here *d*_min_, measured from cell positions) and used it to construct a vessel-centred penetration landscape. This landscape corresponds to the response surfaces presented in the previous section (Fig. 2B to D).

### Domain and source column change effective penetration

We next repeated the cylindrical experiment at the scale of the tissue. In the Cylinder spatial-domain reference, the same cylindrical configuration was embedded in the larger ST-derived domain, with a source column of five voxels, as in the tissue model, instead of ten. Its larger domain and shorter source column reduce the effective source-to-volume ratio, and penetration was weaker than in the smaller Cylinder reference in all 17 conditions simulated in both, by 17 to 118 µm (median 47 µm; BM0). Preservation of geometry alone therefore does not preserve the effective drug response. The two configurations have the same block of cells around the source and differ in the length of the source column must also be matched before an idealised configuration can serve as a reference for a tissue-scale one (Fig. 3).

Before simulating the full ST-derived vascular layout, we defined a Spatial regular test using the same tissue dimensions, cell distribution and ECM architecture, but replacing the complex vasculature by two regularly spaced drug-source columns, each represented by five Dirichlet source voxels (Methods). This test was designed as an intermediate step between the controlled geometric reference and the ST-derived vascular layout, allowing us to isolate the effect of vascular arrangement while preserving the tissue-scale domain. As this configuration consists of two source columns surrounded by cells embedded in the spatial domain, the appropriate comparison is the Cylinder spatial-domain reference rather than the smaller Cylinder reference, because it shares the domain size and the length of the source column; cell composition and ECM differ between the two. Once this scale effect is controlled for, the Spatial regular test and the Cylinder spatial-domain reference show very similar minimum effective distances across the explored parameter combinations, with differences generally below the diameter of a cell (17 µm) (Fig. 3). Despite the regular vascularisation, however, the two sources did not behave identically. Across all tested conditions, the left vessel showed a systematically shorter effective distance than the right one (Fig. 3D), indicating lower effective killing in its surrounding region. One possible explanation is the asymmetric distribution of ECM around the two drug sources. In the present model, ECM acts as a physical constraint on cell movement rather than as a diffusion-altering material, so any contribution of ECM to this asymmetry should be interpreted as an ECM- and architecture-associated local effect rather than as direct evidence for ECM-dependent drug transport.

These controlled comparisons provide a practical way to distinguish behaviour consistent with the controlled references from behaviour requiring additional spatial explanations. When the observed *d*_min_ in a spatial simulation is close to the cylindrical reference, the behaviour is consistent with basic source-centred drug delivery constraints. Deviations from this expectation indicate that additional factors are shaping effective drug response. In the present model, these include (i) differences in the effective source-to-volume ratio between simple and complex domains, (ii) ECM-mediated mechanical exclusion that changes the space available to surviving cells without altering drug diffusion and (iii) the overlap of the exposure fields of neighbouring sources and other local architectural effects not captured by the controlled geometric references. At high drug concentrations, an additional deviation may arise when treatment-induced cell loss changes the effective geometry of exposure, shifting the system towards a more efficient transport regime.

### The ST-derived vascular layout is broadly consistent with the cylindrical reference but deviates at high exposure

We finally simulated the Real spatial test on the transcriptomics-informed tissue model, in which drug sources were placed at the endothelial positions inferred from the spatial omics data. This produced a heterogeneous drug-exposure landscape in which vascular density varied strongly. Across the explored concentration and diffusion values, the simulations converged to multiple non-zero steady states with markedly different final cell burdens, showing that the combination of vascular layout and exposure conditions produces distinct treatment outcomes (Fig. 4). In total, 85 simulations were run across all concentration and diffusion combinations explored for the real vascular layout. Distance analyses were available for 27 of these conditions (five diffusion coefficients, concentrations from 8 × 10⁻⁸ to 2 × 10⁻⁵), of which the 23 with a Cylinder reference run at the same diffusion coefficient and concentration (10⁻⁷ to 10⁻⁵) were retained for the comparison below.

A representative family of growth curves for D= 1250 µm²/min across increasing concentrations showed eight clearly distinguishable steady states, with final total cell counts spanning approximately 39,000 to 69,000 cells. The growth curves explicitly show convergence toward stable population levels (Fig. 4B), while representative endpoint maps at fixed diffusion are provided in Supplementary Fig. S6. These observations support the use of a distance metric, *d*_min_, as a steady-state descriptor rather than as a measurement of a transient configuration.

Drug response in the tissue-derived simulations was evaluated over a concentration-diffusion space using this readout. In configurations with multiple endothelial source regions, each region can contain several Dirichlet source voxels; *d*_min_ was therefore computed from the centroid of each of the 48 regions using the same 20-nearest-cell definition given in Methods. In all 27 conditions the minimum fell on the same region, a single source column of five voxels that is the second most isolated of the 48 (no other source column within 268 µm, against a median of 109 µm) and has the largest share of the initial tumour (2011 of 19,068 cells). The least effectively treated place in this tissue is thus the tumour around an isolated vessel, the situation that the Cylinder reference idealises. The reference for this vessel is the Cylinder reference in its original domain, whose maximum distance to the source (500 µm) matches the extent of the vessel’s territory (502 µm).

To connect these results with the controlled geometric references, we compared the effective distances measured in the Real spatial test with those predicted by the Cylinder reference, which provides the corresponding vessel-centred geometric reference (the mean of its BM0 and BM2 values at the same diffusion coefficient and concentration; Methods). In 15 of the 23 conditions, the minimum effective distance of the Real spatial test lay within one cell diameter (17 µm) of the cylindrical prediction (Fig. 4D; median difference −5.6 µm). This count depends on the number of neighbours from which the distance is measured and ranges from 13 to 16 of 23 across them (Supplementary Table S3). Of the remaining eight conditions, four, at intermediate concentrations and low diffusion (three at D = 500 and one at D = 1000 µm²/min), gave a smaller distance in the tissue than in the reference (by 17.2 to 27.3 µm), that is, surviving cells lay closer to the source; the other four, at the highest concentrations, gave a larger one. This indicates that much of the tissue-scale behaviour is consistent with the vessel-centred cylindrical exposure once domain scale and effective source-to-volume ratio are considered. This comparison sets a minimum over 48 source regions against a single source column, and is therefore subject to the comparability caveat given in Methods.

A systematic deviation appeared, however, at high diffusion coefficients and drug concentrations, where the Real spatial test showed larger effective distances than the cylindrical prediction, by 21.2 to 60.2 µm in four conditions, which are the highest concentrations compared at D = 500, 1000, 2000 and 3000 µm²/min. One possible reading is that a single isolated vessel is no longer the appropriate reference: for instance, in these four conditions the 20 living BM0 and BM2 cells nearest to the vessel that sets d_min_ lie on average 267 to 360 µm from it, at or beyond the distance to the nearest source column of another region (268 µm; median over the 48 regions, 109 µm). This shift is also consistent with the idea that treatment-induced cell loss reconfigures the effective geometry of the tissue itself: as cells are eliminated, the surviving tissue becomes spatially reshaped, and the resulting exposure pattern moves towards a more efficient transport regime, away from the radial exposure of the Cylinder reference and towards planar exposure (Fig. 4E). A boundary effect is also possible: in the example of Fig. 4E the surviving cells lie close to the ECM frame of the domain border, where they receive drug from inside the domain only (Methods). The first two explanations, a neighbouring source and a tissue reshaped by cell loss, rest on features of the tissue that the Cylinder reference lacks, and both predict a larger distance than around an isolated vessel. In the other 19 conditions, the tissue did not exceed the cylindrical prediction by more than one cell diameter. Thus, the ST-derived simulations remain largely interpretable using the controlled geometric references, but also reveal conditions in which tissue remodelling and local architecture can shift the effective response away from simple radial exposure.

### Residual sensitive BM1 cells lie farther from the vessels than other surviving cells

Because BM1 was the most treatment-sensitive model variant in the controlled geometric references, it provided a stringent test of residual survival in the tissue-derived domain. The observation comes from 36 simulations of the Real spatial test across several diffusion coefficients and drug concentrations, all analysed with the same automated pipeline. In four of these simulations, residual BM1 cells (14 in total) remained alive at the analysed time point. For each such cell, the in-plane distance to the nearest of the 48 region centroids was ranked among the corresponding distances of all living tumour cells of the same simulation. This gives a normalised rank u whose expected value under random placement is 0.5 (Methods). The mean u of the BM1 cells exceeded 0.5 in all four simulations (0.68 to 0.88).

Based on this observation, we selected the D= 500 µm²/min and C=10^−7^ condition for targeted replication because it provided the clearest niche-level configuration in the analysis. Five independent simulations retained 4, 4, 5, 2 and 8 living BM1 cells, respectively, at their final spatial endpoints, yielding 23 additional residual cells. In all five, the mean of u exceeded 0.5 (0.67 to 0.84). Taking the simulation as the unit, because the BM1 cells of one simulation are survivors and their daughters, residual BM1 cells lay farther from the nearest vascular region than the other surviving cells of the same simulation in all nine simulations (exact sign test, p = 0.004, two-sided; Fig. 5A). In the five replicates alone, which were run after the effect was first seen, the result held in 5 of 5 (p = 0.031, one-sided, the smallest value attainable with five simulations). Residual BM1 cells were therefore preferentially localised away from the vessels to a degree that could not be explained by tissue geometry alone.

### FADD loss enables regrowth of residual BM1 beyond the spatial distribution of the sensitive phenotype

We next tested whether disruption of the drug-responsive apoptotic pathway could enable renewed growth of this residual population. Five independent simulations received a permanent FADD=0perturbation at 80,000 minutes, when 11–34 living BM1 cells remained. Before perturbation, control and FADD-off simulations followed broadly comparable BM1 population trajectories and showed no major systematic differences in BM1 abundance, total cell number, local oxygen availability or mechanical pressure (at 80,000 minutes, 16 to 27 living BM1 cells in the controls and 11 to 34 in the FADD-off simulations; exact permutation test, p = 0.60). The marked separation between the groups emerged only after the scheduled perturbation (Fig. 5B).

Four of the five FADD-off simulations subsequently underwent substantial BM1 expansion, becoming apparent between approximately 120,000 and 140,000 minutes. At the common endpoint of 160,000 minutes, controls contained 3–9 living BM1 cells (mean 5.2±2.4), whereas FADD-off simulations contained 8–236 cells (mean 133.6± 82.5; Fig. 5C). This corresponded to a mean difference of +128.4 BM1 cells and a 25.7-fold difference between group means. The Hodges–Lehmann location-shift estimate was +132 BM1 cells, with an exact interval of approximately +4 to +232 cells, while a descriptive percentile bootstrap gave a 95% confidence interval of approximately +58.2 to +189.6 cells for the difference in means. The exact two-sided independent permutation test gavep= 0.01587. With five simulations per group, the permutation test has limited resolution, and the result is therefore interpreted together with the magnitude of the effect and the replicate-level trajectories rather than from the pvalue alone.

FADD loss was also accompanied by a marked change in the spatial distribution of BM1 cells, measured with the same rank u among all living tumour cells. Immediately before the perturbation, at 80,000 minutes, the two groups did not differ (per-replicate mean of u, 0.58 in both; exact permutation test, p = 0.99). At 160,000 minutes, BM1 cells of the FADD-off simulations lay closer to the vessels than those of the controls: the mean of u was 0.13 against 0.71 (exact two-sided permutation test, p = 0.008, the smallest attainable with five simulations per group), with all five FADD-off simulations below 0.5 and all five controls above it (Fig. 5D and Supplementary Fig. S9). Thus, while BM1 cells of the controls remained away from the vessels, the FADD-off population expanded in the regions closest to them.

The same redistribution appears in the distances themselves: at 160,000 minutes, the median distance of BM1 cells to the nearest region centroid was 36 to 107 µm in the FADD-off simulations and 190 to 288 µm in the controls, against 190 to 191 µm for all living cells.

The remaining FADD-off simulation did not undergo substantial net population expansion, despite successful application and maintenance of FADD=0. BM1 cells nevertheless continued to divide, with at least 26 new BM1 cell IDs appearing after perturbation and 37 distinct BM1 cells observed across the post-intervention period. Its limited net growth coincided with substantially stronger mechanical inhibition than in the expanding simulations. At 80,000 minutes, the median BM1 pressure was 1.723, 10 of 11 cells had pressure above 1, eight had pressure at or above 1.5, and the mean pressure-dependent proliferation multiplier was only 0.076; this fell to approximately 0.007 at 90,000 minutes (Supplementary Fig. S10). FADD loss therefore enabled continued BM1 proliferation in this replicate. The same simulation, however, began the perturbation with 11 living BM1 cells, against 27 to 34 in the expanding simulations, and with five simulations the roles of initial population size, stochastic loss and mechanical constraint in the absence of net expansion cannot be separated.

Taken together, the localisation and FADD-loss experiments support a model in which low-accessibility regions can preserve a sparse population of treatment-sensitive BM1 cells that subsequently provides a reservoir for resistance-enabled regrowth. Following disruption of the apoptotic response, this population can expand into drug-exposed regions that do not support persistent sensitive BM1 at steady state, although the magnitude of regrowth may depend on the size of the residual population and on the local mechanical environment. The low-accessibility niche is therefore interpreted as preserving the cellular substrate from which resistant regrowth can emerge, rather than as the direct cause of the subsequent expansion. The scheduled perturbation represents a mechanistic stress test and is not intended to model spontaneous mutation acquisition.

### A reference set for cell-based drug transport

The cylinder is one member of a set of four controlled geometric references (Methods, Fig. 6) that we deposit as reusable test cases; the Prism and Sphere references bracket it. Within the explored parameter space, the same concentration-diffusion combination produced distinct steady-state distances (count-derived, *d_N_*) under planar, cylindrical and spherical exposure, and the concentrations and diffusion coefficients at which survival declines differ between geometries (Fig. 6).

The Prism reference produced the greatest effective penetration, followed by the Cylinder reference, whereas the Sphere reference produced the lowest effective penetration. This ordering defines a geometric bracket for drug response (Fig. 6). We note that these three configurations differ in source count as well as geometry (Supplementary Table S1; Methods), so these bounds should be read as a property of the configurations as specified, not of geometry in isolation. For this comparison the three references are measured with the count-derived distance d_N_ (Methods). The ordering held in all six combinations of variant, diffusion coefficient and concentration available for the three references, but in only one were all three values simulated rather than interpolated and below their domain ceilings (BM0, D = 500 µm²/min, C = 10⁻⁴: Sphere 102 µm, Cylinder 446 µm, Prism 662 µm). This combination is not among the conditions analysed in the Real spatial test, none of which has a Sphere value.

Within the explored setups, the Prism and Sphere references define the upper and lower geometric limits of effective penetration, respectively. They are included for this purpose rather than as plausible tissue geometries. Despite the geometric differences, the same qualitative cell variant ordering was preserved across the controlled geometric references (Fig. 6). The controlled geometric references therefore separate two determinants of response: one linked to the spatial structure of diffusion and one linked to the cell variant-specific intracellular program.

The Sphere reference used here is based on the spheroid setup of PhysiBoSS [12, 13], so that the reference set connects to an existing, published configuration. All four configurations and the Spatial regular test are deposited with their parameter files and random seeds (Code availability).

## Discussion

This work simulates drug response on a tumour architecture taken from a measured sample, and supplies the reference framework needed to interpret the result. PhysiSpatial converts spatial-transcriptomics annotations into simulation-ready PhysiBoSS inputs, so that a sample-derived tissue, its vascular layout and its transcriptomics-informed intracellular states enter a single dynamic model. The controlled geometric reference simulations, together with a distance-based readout, then make the resulting drug-penetration results interpretable and comparable. The Prism, Cylinder and Sphere configurations span planar, radial and isotropic exposure; the Cylinder spatial-domain reference shows that preservation of geometry alone does not preserve the effective drug response; and *d*_min_ provides a single outcome-based number that integrates transport with model-variant-specific sensitivity.

Tissue-derived simulations were consistent with vessel-centred cylindrical reference to within one cell diameter in 15 of the 23 conditions compared, so that the response of a measured tissue can be read against a controlled baseline. The clearest departure was found at the highest concentration compared for four of the five diffusion coefficients, where drug action in the tissue reached further than around an isolated vessel (Fig. 4D). This is the regime in which treatment removes most cells, and the explanations it admits (cell loss reaching neighbouring sources, a tissue remodelled towards more efficient transport, or the domain boundary) make distinct predictions that controlled configurations of the kind introduced here can separate. The readout was also sensitive enough to resolve a consistent difference between the two source columns of the regular test (Fig. 3B,D; Supplementary Table S1). In this tissue, the angular arrangement of the vessels added no information on the local response beyond their density, which supports a single vessel-centred reference for the main comparison (Fig. 4C,D).

Residual cells of the most sensitive variant lay farther from the vessels than the other surviving cells of their simulation in all nine simulations in which they persisted, and an imposed loss of FADD allowed that residual population to expand in four of five replicates. Each of these observations can be interpreted only against a baseline, which the controlled geometric references provide.

The reference set draws on two older traditions. Its geometries, and the observation that penetration distance depends jointly on transport parameters, source geometry and domain size, go back to Krogh and Thiele [19, 21]; this study adds their use as a baseline for simulations initialised from measured tissue, with a cell-level response and a tissue that treatment reshapes. Its purpose comes from computational fluid dynamics, where codes are verified against catalogues of cases with exact solutions [38, 39] and implementations are compared on shared cases with reference results. Here each role fits one output. The drug field has exact solutions, so the configurations serve as verification cases for it. The distance dmin depends on stochastic cell fates in a changing tissue and has no exact solution, so the deposited values are reference results for comparing implementations [18].

Community efforts towards open benchmarking of cell-based models have shown that the field lacks shared reference cases against which independent implementations can be checked [18]. The configurations described here are candidates for that role: they are fully specified, their parameters are tabulated (Supplementary Table S1) and their expected qualitative behaviour is documented (Figs. 2B-D, 3 and 6). We deposit the complete configuration files, parameter sets and random seeds so that they can be re-run with PhysiBoSS or translated to other cell-based modelling platforms. They are reproducible reference cases, not externally validated benchmarks, and their value lies in being identical across groups. Because effective penetration changed when the cylinder was embedded in a larger domain with a shorter source column, an idealised reference has to be reported together with its domain and sources (Supplementary Table S1).

The simulated distances should be read against tissue measurements. Doxorubicin fluorescence in solid tumours decreases steeply with distance from vessels, with a median of roughly 40-50 µm and few cells exposed beyond about 100 µm [6], taxane penetration is similarly limited [40], and comparable limits have been reported across cytotoxic classes [7, 41]. In the Cylinder reference, distances measured from cell positions, increase with concentration and diffusion up to 500 µm, the value given when no cell survives; for the most sensitive variant at D = 500 µm²/min and C = 10⁻⁷ (Fig. 2C), the condition of the replicate simulations, the distance is about 50 µm, of the same order as these measurements (Fig. 5). Several features of the model allow larger distances than in tissue: the source is held at constant concentration indefinitely, with no blood flow or passage across the vessel wall [23]; the drug is removed only by first-order decay, with no binding or active uptake by cells [24]; and no interstitial pressure opposes transport [42]. The explored regime therefore corresponds to a well-penetrating small molecule under idealised delivery, and the absolute distances should be treated as upper bounds. The comparison is also indirect, because the model reads out where the apoptotic response fails, not where the compound becomes undetectable.

Our design has several limitations. This is a methodological study, not a patient-level predictive model, based on two adjacent sections from one public tissue block. The synthetic z layers are unmeasured, so the configuration is quasi-two-dimensional; the model variants are operational clusters, not validated cell types; the ECM excludes cells placement, but does not alter drug transport; and constant sources do not represent a realistic dosing schedule. Real spatial test and Cylinder conditions are single runs without a stationarity test, and run-to-run variation of dmin was measured in one condition only. The tissue-cylinder comparison rests on one endothelial region, the one that sets *d_min_*, and *d_min_*, as a minimum over sources, depends on their number. Validation in further tissues and against measured drug distributions is still needed.

Future work will extend PhysiSpatial to additional omics layers, incorporate ECM-dependent transport where biologically justified, integrate pharmacodynamic and physiologically based pharmacokinetic models, and replace scheduled resistance perturbations with spontaneous mutation, inheritance and clonal-selection dynamics. The drug field of each reference configuration will be compared with its closed-form solution, as solvers are verified in computational fluid dynamics [38]. Additionally, and to have a cross-sample generalisation, we will apply the pipeline across multiple public ST samples and tumour types to ask whether departure from cylindrical behaviour is a reproducible property of tissue architecture.

## Data availability

The spatial-transcriptomics data analysed in this study are publicly available from 10x Genomics as Human Breast Cancer (Block A Section 1) and Human Breast Cancer (Block A Section 2) [27, 28].

## Code availability

The PhysiSpatial workflow and accompanying documentation are publicly available in the Barcelona Supercomputing Center Life Sciences GitHub repository [34].

## Author contributions

## Competing interests

## Acknowledgements

This work was supported by the European Commission (grants CREXDATA 101092749, PerMedCoE 951773, EDITH-CSA 101083771, and Hanami EUROHPC-JU-2022-INCO-0401). AM acknowledges funding from the Generalitat Valenciana GenT programme under project CIDEXG/2023/22 and CIESGT/2025/02. The authors thank Miguel Ponce-de-Leon for discussions on this work. The authors acknowledge the Spanish Supercomputing Network and the computational resources provided by MareNostrum 5 at the Barcelona Supercomputing Center. Part of the simulations were performed on the Garnatxa HPC cluster at the Institute for Integrative Systems Biology (I2SysBio), a joint centre of the University of Valencia and the Spanish National Research Council.

## Notes

### Competing Interest Statement

The authors have declared no competing interest.

