## Supplementary material for "PhysiSpatial: simulating drug response on spatial transcriptomics-derived tumour architecture with controlled geometric references": Supp Information


#### Transcriptomics-informed Boolean model variants

To reduce the complexity of the tumour-associated transcriptional variation inferred from the spatial transcriptomics data, spots were assigned to three operational simulation groups with distinct functional signatures, as described in the main text. These groups, denoted BM0, BM1 and BM2, were used to configure three transcriptomics-informed variants of the generic cancer Boolean model of Fumiã et al. [1]. They are model classes for the proof-of-concept simulations and are not presented as validated tumour cell types or clinical subtypes.

PROFILE_v2 [2] was applied separately to the mean RNA-expression profile of each simulation group. This procedure generated three Boolean-model configurations that share the same regulatory structure but differ in their probabilistic parameters and effective signaling behavior. We then analyzed these models with MaBoSS [3], focusing on their baseline dynamics and on their sensitivity to systematic single-node perturbations.

We first performed a systematic single-node knockout analysis across the three transcriptomics-informed Boolean model variants and summarized the resulting phenotypic outputs using a WT-centered principal component analysis (PCA; Figure S1). For this analysis, the phenotypic space was defined using the steady-state probabilities of Apoptosis, Proliferation, GLUT1, GSH, VEGF and COX4I2. Although many perturbations remained close to the WT state, the global structure of the phenotype space differed across the three model variants, indicating that each transcriptomics-informed context changes which regulatory modules dominate the accessible phenotypic responses.

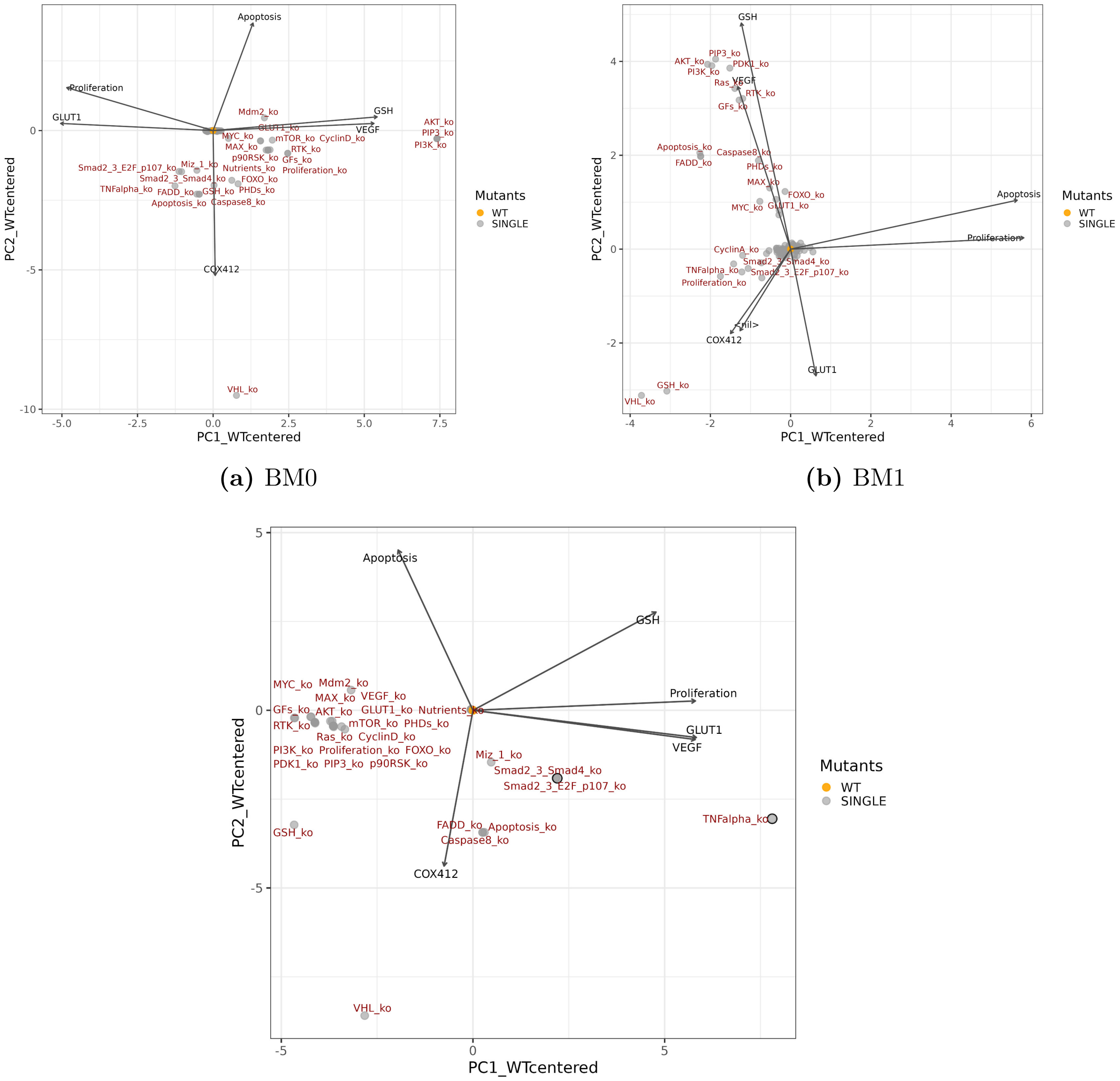


**(a)** BM0

**(b)** BM1

**(c)** BM2

**Figure S1: WT-centered PCA of single-node knockout phenotypes in the three transcriptomics-informed Boolean model variants.** Principal component analysis was performed using the steady-state probabilities of Apoptosis, Proliferation, GLUT1, GSH, VEGF and COX4I2 as phenotypic readouts. Each point corresponds to the phenotype induced by a single-node knockout, centered relative to the WT simulation of the corresponding model variant. The three models show different perturbation landscapes, indicating that transcriptomics-informed parameterization reshapes the effective phenotype space and changes which regulatory modules dominate the response to perturbation.

To characterize the baseline behavior of the three model variants, we then compared the temporal dynamics of the same phenotypically relevant readouts, including Apoptosis, Proliferation, GLUT1, GSH, VEGF and COX4I2 (Figure S2). Although the three models share a common network structure, they displayed clearly distinct dynamic trajectories, indicating that transcriptomics-informed parameterization substantially reshapes the effective signaling landscape of the model. In particular, the balance between proliferative and apoptotic tendencies differed across the three profiles, supporting their interpretation as distinct functional simulation states.

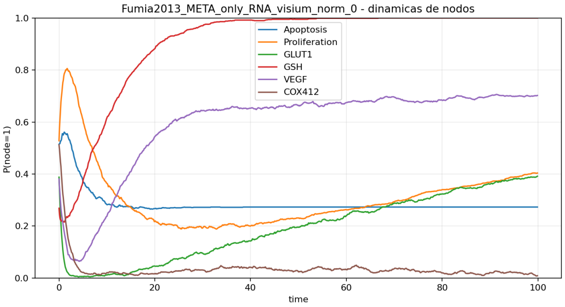


**(a)** BM0

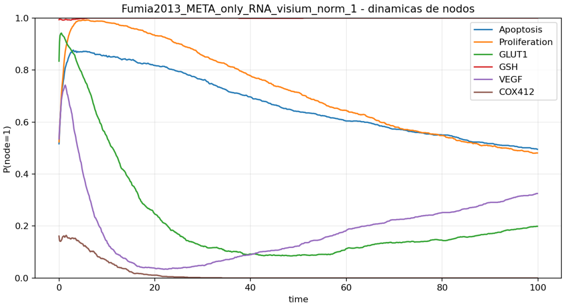


**(b)** BM1

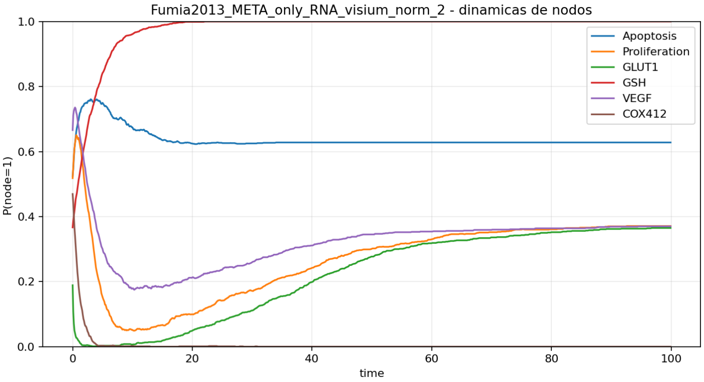


**(c)** BM2

**Figure S2: Baseline dynamics of key phenotypic and metabolic nodes in the three transcriptomics-informed Boolean model variants.** Time-course simulations were performed with MaBoSS for the transcriptomics-informed model variants BM0, BM1 and BM2. The trajectories shown correspond to Apoptosis, Proliferation, GLUT1, GSH, VEGF and COX4I2. Despite sharing the same network structure, the three models display distinct dynamic behaviors, supporting their interpretation as functionally different intracellular states derived from the spatial transcriptomics-defined tumour-associated simulation groups.

In BM0, the largest deviations from WT were associated with perturbations of survival-related signaling, particularly the PI3K–PIP3–AKT axis, as well as with hypoxia-related regulation through VHL. This suggests that in this context the phenotypic landscape is strongly shaped by pro-survival and oxygen-sensing mechanisms. In BM1, the distribution of knockout states was comparatively more compact around WT, consistent with a more buffered response to single-node perturbations, although redox- and stress-related components such as GSH still contributed substantially to the main directions of variation. In BM2, the phenotype space was more strongly structured along directions associated with proliferation, metabolism and angiogenic adaptation, including Proliferation, GLUT1 and VEGF, together with an additional axis capturing variation toward apoptotic outcomes.

Because our goal was to apply a shared pro-apoptotic treatment-like input in downstream PhysiBoSS simulations, we sought a target that could consistently bias the three model variants toward lower proliferation and higher apoptosis. Among the tested perturbations, TNF$\alpha$ emerged as a suitable candidate because it produced a pro-apoptotic and anti-proliferative shift in all three profiles, although with different magnitudes depending on the model. This profile-dependent behavior is directly relevant for a spatially heterogeneous tumour, where different subpopulations are expected to respond unequally to the same treatment.

To further examine this candidate perturbation, we evaluated the effect of progressively increasing TNF$\alpha$ perturbation on the final probabilities of Apoptosis and Proliferation in the three model variants (Figure S3). The response was heterogeneous across profiles. BM1 showed the strongest increase in apoptosis across the explored TNF$\alpha$ perturbation range, whereas BM0 and BM2 showed more moderate but still consistent pro-apoptotic shifts. In contrast, the reduction in Proliferation was strongest in BM0 and BM2, while BM1 displayed a weaker anti-proliferative response. Thus, the three models differed not only in their global knockout sensitivity landscape, but also in how they partitioned the TNF$\alpha$ response between apoptotic and proliferative outputs.

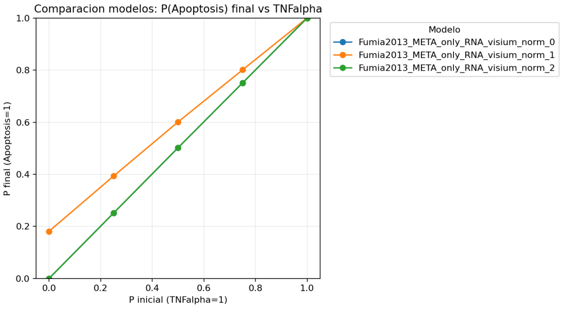


**(a)** Final Apoptosis probability

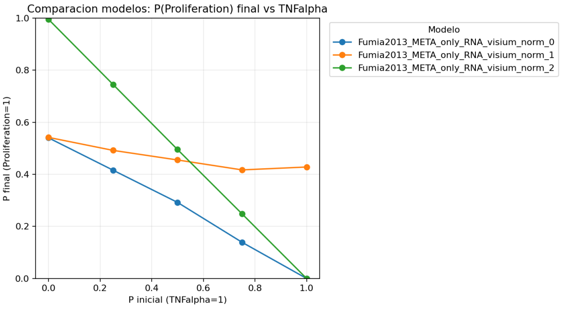


**(b)** Final Proliferation probability

**Figure S3: Effect of TNF$\alpha$ perturbation on apoptotic and proliferative outputs in the three transcriptomics-informed Boolean model variants.** The final probabilities of Apoptosis and Proliferation were evaluated across increasing levels of TNF$\alpha$ perturbation in BM0, BM1 and BM2. All three models show a treatment-consistent shift toward reduced proliferation and/or increased apoptosis, but the magnitude and balance of the response are profile-dependent. This heterogeneous behavior motivated the use of a TNF$\alpha$-linked perturbation as a common treatment axis in the downstream PhysiBoSS simulations.

Taken together, these analyses indicate that the three transcriptomics-informed Boolean model variants share a common qualitative response to TNF$\alpha$ perturbation, but differ substantially in the strength and balance of that response. This makes TNF$\alpha$ a suitable perturbation for downstream multiscale simulations, as it provides a common treatment axis while preserving simulation-group-specific heterogeneity. In the PhysiBoSS simulations, this heterogeneous intracellular sensitivity is then combined with differences in tissue architecture and drug accessibility, allowing us to study how molecular and spatial heterogeneity jointly shape treatment outcome.

### Computer cluster setup

Most simulations were performed on the MareNostrum 5 supercomputer at the Barcelona Supercomputing Center, Barcelona, Spain, using the General Purpose Partition (GPP). MareNostrum 5 GPP comprises 6,192 standard nodes based on Intel Sapphire Rapids processors and an additional 216 high-memory nodes (GPP-HighMem). Each standard GPP node contains two Intel Xeon Platinum 8480+ processors (112 cores in total), 256 GiB DDR5 memory, 960 GB NVMe local storage, and NDR200 InfiniBand interconnect. GPP-HighMem nodes provide 1,024 GiB of memory and were used for the most demanding simulations.

The *Prism reference*, *Cylinder reference*, and tissue-scale spatial simulations were run on standard GPP nodes. Typical wall-clock times were approximately 30–36 h for the *Prism reference* and

42–48 h for the *Cylinder reference*, *Cylinder spatial-domain reference*, *Spatial regular test*, and *Real spatial test*. Due to its substantially higher memory requirements, the *Sphere reference* was executed on GPP-HighMem nodes and required between 48 h and 10 days. Part of the simulations were performed on the Garnatxa HPC cluster (I2SysBio), as stated in the main manuscript.

For convenience, Table S1 summarises nominal source coordinates and computational domains. The Cylinder reference uses a single vertical column of ten Dirichlet voxels (one unique source in XY); the Cylinder spatial-domain reference uses a five-voxel column. The Spatial regular test specifies two five-voxel columns, whereas Real spatial specifies 360 three-dimensional coordinates in 72 columns that were merged to 48 regions for the distance analyses. In the saved implementation, header handling led to 359, rather than 360, loaded Real spatial source nodes and nine, rather than ten, active source nodes in the Spatial regular test. Those implementation counts do not change the number of distinct XY regions analysed. All test classes explored the same five diffusion coefficients. Replicability tests also explored concentrations outside the tabulated response-survey ranges.

**Table S1: Summary of simulation tests and parameter ranges.** Domain size is reported in micrometers, with the characteristic maximum distance to the drug source given in parentheses when applicable. Source-voxel counts are the declared values in the input configurations. All tests were simulated using diffusion coefficients of 500, 1000, 1250, 2000 and 3000 $\mu m^2/min$.

| Category | Test name | Domain (max distance to drug source) | Drug-concentration range | Declared source voxels |
|---|---|---|---|---|
| Geometric references | Prism reference | $1180 \times 360 \times 360$ (1000) | $10^{-8}$–$10^{-2}$ | 100 |
| | Cylinder reference | $1120 \times 1120 \times 260$ (500) | $10^{-8}$–$5 \times 10^{-4}$ | 10 |
| | Sphere reference | $2000 \times 2000 \times 2000$ (1000) | $10^{-7}$–$10^{-3}$ | 100 |
| | Cylinder spatial-domain | $2580 \times 1740 \times 280$ | $10^{-8}$–$10^{-2}$ | 5 |
| Real-tissue spatial tests | Spatial regular | $2580 \times 1740 \times 280$ | $10^{-7}$–$10^{-4}$ | 10 |
| | Real spatial | $2580 \times 1740 \times 280$ | Varies by $D$ | 360 |

*Source counting note.* Declared voxels are input source-grid coordinates, not independent in-plane sources. The table reports the nominal counts specified in the input configurations, rather than independently verified counts of active Dirichlet nodes. In Real spatial, 360 specified XYZ locations correspond to 72 XY columns grouped into 48 analytical endothelial regions. The 48 region centroids are not extra Dirichlet nodes. The $d_{\min}$ readout uses the regions, not the number of source voxels. For Spatial regular the two source columns are the relevant geometrical units. The 27 position-evaluable Real spatial conditions covered $8 \times 10^{-8}$ to $2 \times 10^{-5}$ (the full concentration screen was wider and nonuniform across $D$).

#### Replicability study of the drug simulations

To evaluate the robustness of the steady-state estimates, we performed an additional replicability analysis using BM0 in the *Prism reference* and the *Sphere reference*. For each diffusion coefficient, we ran 20 independent replicates. Each replicate consisted of a battery of simulations covering a concentration gradient for the corresponding diffusion value.

Despite the stochastic intracellular component of the model, introduced through the non-zero `time_stochasticity` parameter, the resulting steady states were highly reproducible. Across replicates, standard deviations were consistently low, supporting the use of the steady-state distance metric as a robust summary of treatment outcome. Slightly larger dispersion was observed only under conditions associated with the smallest residual populations, where small differences in the balance between proliferation and drug-induced death have a proportionally larger effect. Figures S4 and S5 summarize the BM0 replicability analyses for the *Prism reference* and the *Sphere reference*, respectively, across the five diffusion coefficients explored.

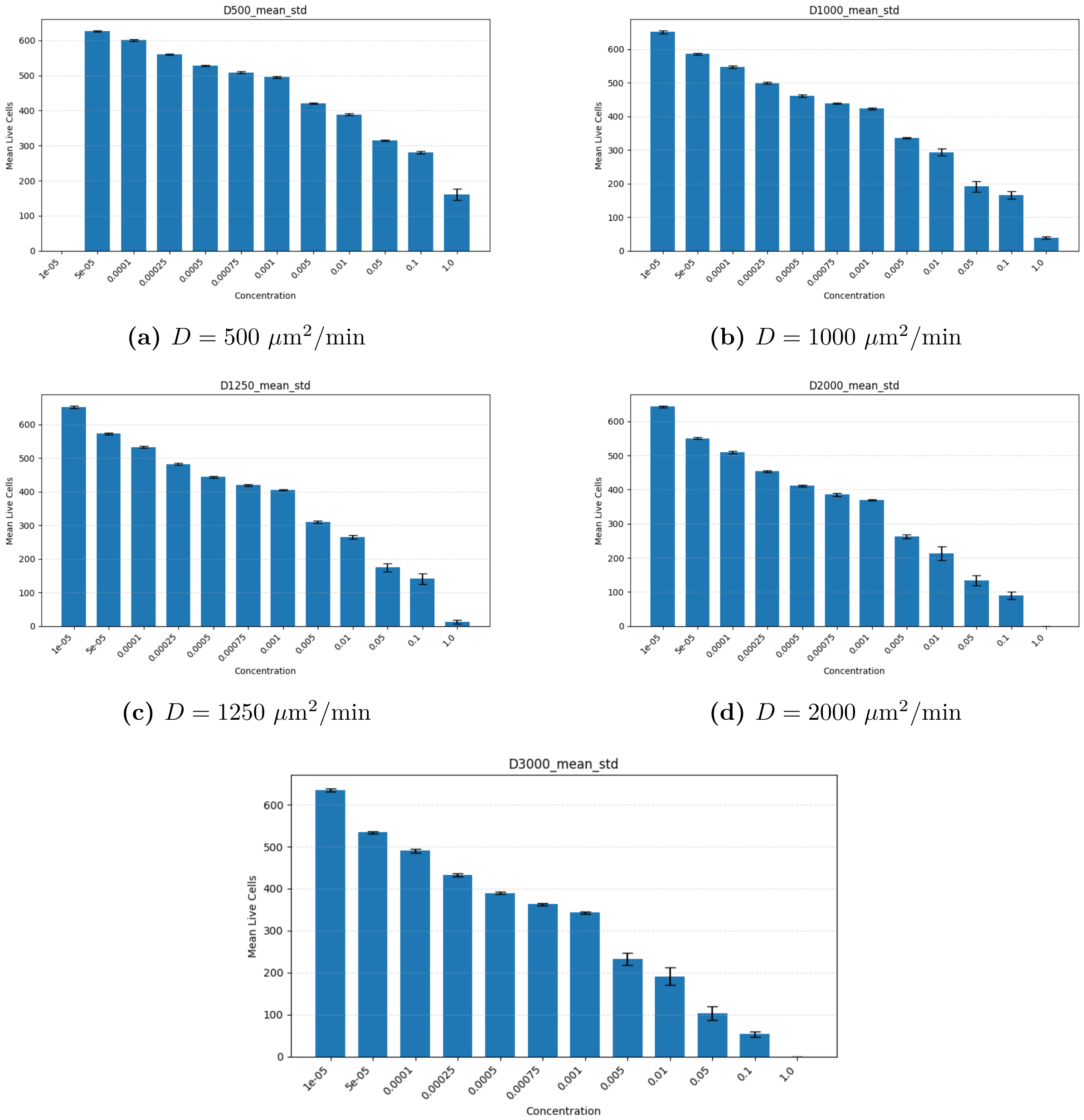


**(a)** $D = 500\ \mu\mathrm{m}^2/\mathrm{min}$

**(b)** $D = 1000\ \mu\mathrm{m}^2/\mathrm{min}$

**(c)** $D = 1250\ \mu\mathrm{m}^2/\mathrm{min}$

**(d)** $D = 2000\ \mu\mathrm{m}^2/\mathrm{min}$

**(e)** $D = 3000\ \mu\mathrm{m}^2/\mathrm{min}$

**Figure S4: Replicability analysis for BM0 in the *Prism reference*.** For each diffusion coefficient, bars show the mean steady-state live-cell count across 20 replicate runs for each concentration, and error bars indicate the corresponding standard deviation. Variability remains low across most concentration values, supporting the robustness of the steady-state readout.

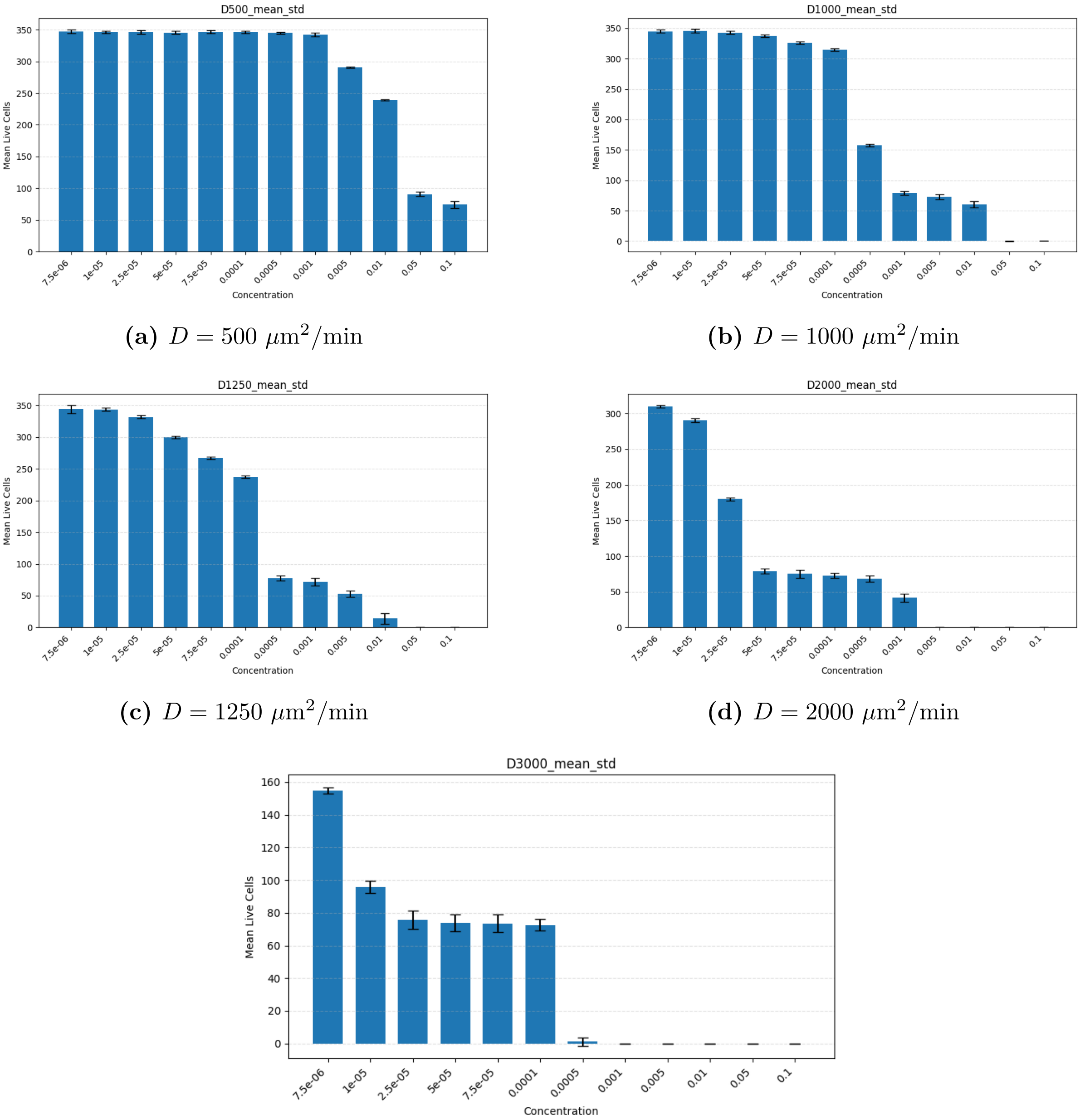


**(a)** $D = 500\ \mu\mathrm{m}^2/\mathrm{min}$

**(b)** $D = 1000\ \mu\mathrm{m}^2/\mathrm{min}$

**(c)** $D = 1250\ \mu\mathrm{m}^2/\mathrm{min}$

**(d)** $D = 2000\ \mu\mathrm{m}^2/\mathrm{min}$

**(e)** $D = 3000\ \mu\mathrm{m}^2/\mathrm{min}$

**Figure S5: Replicability analysis for BM0 in the *Sphere reference*.** For each diffusion coefficient, bars show the mean steady-state live-cell count across 20 replicate runs for each concentration, and error bars indicate the corresponding standard deviation. As in the *Prism reference*, variability remains low in most regimes and increases mainly near the transition between population persistence and eradication.

### Additional spatial-domain analyses

#### Additional Real spatial endpoint configurations

The main text summarises the Real spatial test using growth curves and vessel-centred distance analyses (main Fig. 4). Figure S6 shows two illustrative terminal tissue maps at $D = 1250\ \mu\mathrm{m}^2/\mathrm{min}$. They are illustrative endpoint examples separate from the 23 conditions compared with exact Cylinder references in main Fig. 4D.

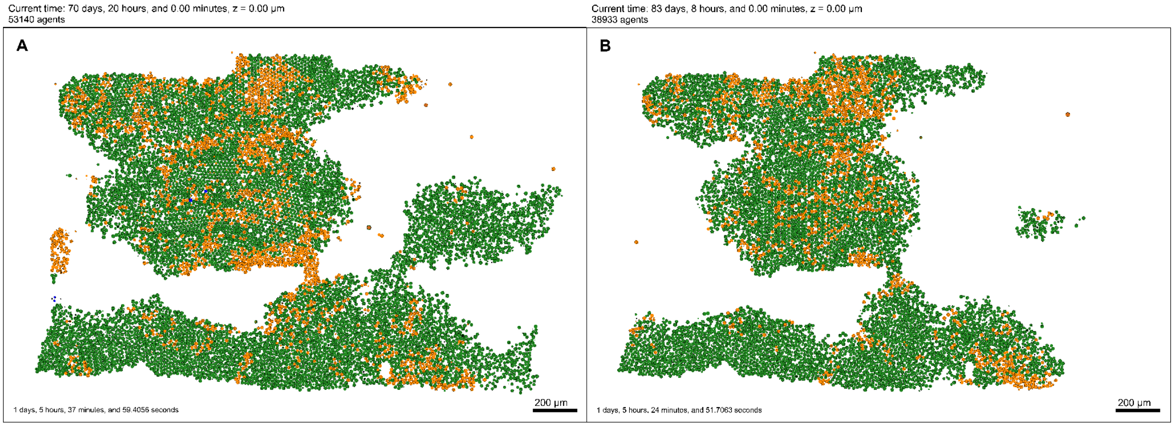


**Figure S6: Illustrative Real spatial endpoint configurations.** Two terminal configurations at $D = 1250\ \mu\mathrm{m}^2/\mathrm{min}$ and nominal source concentrations $2.5 \times 10^{-7}$ (A) and $10^{-5}$ (B), in model concentration units. The maps use the original simulation palette: 🟩 BM0 (green), 🟦 BM1 (blue), and 🟧 BM2 (orange). These illustrative conditions are separate from the 23 exact-reference comparisons in main Fig. 4D.

##### Distance-readout robustness and reference conventions

The primary position-derived readout is $d_{\min} = \min_s d_{20}(s)$, where $d_{20}$ is the average in-plane distance from a source region to its 20 closest living tumour cells. The rank-21–40 window is a sensitivity check, not the main readout. Table S3 collects the comparisons explicitly quantified in the current manuscript. It summarises the aggregate sensitivity and variability of the distance readout. The Cylinder reference comprises one XY source column, whereas Real spatial uses 48 grouped regions. Hence correspondence of minima must not be read as equality of a typical vessel-level response.

#### Residual BM1 localisation and scheduled FADD-loss analyses

##### Rank-based localisation of residual sensitive BM1

A living BM1 cell is assigned its in-plane distance $d$ to the nearest of the 48 grouped vascular centroids. Within the same simulation, this $d$ is converted to a normalised mid-rank, $u = (\mathrm{rank}(d) - 0.5)/N$, among all $N$ living tumour cells. Larger $u$ denotes a greater relative distance from the nearest vascular region. Under random assignment of BM1 labels to the positions of living tumour cells, the expected mean rank is 0.5. Because cells in a run are not independent biological replicates, we average $u$ across its surviving BM1 cells, then use the simulation as the unit for an exact sign test.

We analysed 36 Real spatial simulations using the same automated procedure. Four runs retained 14 living BM1 cells at the analysed endpoints: $D = 500$, $C = 10^{-7}$ (7 cells), $D = 500$, $C = 2 \times 10^{-7}$ (1), $D = 500$, $C = 3 \times 10^{-7}$ (4), and $D = 1000$, $C = 10^{-7}$ (2). The remaining 32 runs contributed zero living BM1. All four positive runs had mean BM1 ranks $\bar{u} > 0.5$ (range 0.68–0.88).

The five targeted $D = 500$, $C = 10^{-7}$ control simulations retained 4, 4, 5, 2 and 8 BM1 cells at their final available spatial endpoints (165,000–168,500 min), giving 23 residual cells. Each also had $\bar{u} > 0.5$ (range 0.67–0.84). Across all nine BM1-positive simulations, 9/9 exceeded 0.5 (two-sided exact sign test $p = 0.004$); in the five targeted additional runs alone, the one-sided exact sign test gives $p = 0.03125$. The results are shown in main Fig. 5A. The five additional runs include two with the same configured random seed but divergent realised trajectories.

#### Scheduled FADD loss and population-level effects

Five FADD-off simulations were launched from $t = 0$, not restarted from or paired with the control simulations. At $t = 80{,}000$ min, all living BM1 cells received permanent FADD=0 and FADD_mutated=1, inherited by daughter cells. The saved state at 80,000 min precedes this assignment. The numbers of living BM1 cells at this time were 23, 27, 27, 16 and 25 in controls and 27, 31, 27, 34 and 11 in the FADD-off simulations. At the common endpoint $t = 160{,}000$ min, controls retained 4, 4, 6, 3 and 9 BM1 cells and FADD-off simulations retained 236, 163, 136, 125 and 8, respectively (Table S2). The groups were analysed using an unpaired test because the trajectories were independently initiated and their configured seed sets were not fully matched. Two controls shared configured seeds; divergent realised trajectories were retained as separate executions.

Control mean±SD was $5.2 \pm 2.4$ and FADD-off mean±SD $133.6 \pm 82.5$: mean difference 128.4 BM1, 25.7-fold ratio of group means. The exact two-sided unpaired permutation test of the difference in means gave $p = 4/252 = 0.01587$. The Hodges–Lehmann shift was +132 BM1 (exact interval approximately +4 to +232), while the descriptive bootstrap percentile 95% interval for the difference in means was +58.2 to +189.6. At $n = 5$ per arm both intervals are wide, and the bootstrap interval is descriptive. Total mean living-cell counts were 55,823.6 (control) and 55,879.8 (FADD-off), a difference of approximately 0.1%, so the major population response was confined to BM1.

**Table S2: BM1 counts per simulation in the targeted control and scheduled FADD-loss experiments.** Rows are run identifiers, not matched control–treatment pairs; the control spatial endpoint was the final available saved state, whereas the other columns use common time points.

| Run | Control last spatial | Control 80,000 | Control 160,000 | FADD-off 80,000 | FADD-off 160,000 |
|---|---:|---:|---:|---:|---:|
| R1 | 4 | 23 | 4 | 27 | 236 |
| R2 | 4 | 27 | 4 | 31 | 163 |
| R3 | 5 | 27 | 6 | 27 | 136 |
| R4 | 2 | 16 | 3 | 34 | 125 |
| R5 | 8 | 25 | 9 | 11 | 8 |
| Mean | 4.6 | 23.6 | 5.2 | 26.0 | 133.6 |
| SD | 2.2 | 4.6 | 2.4 | 8.9 | 82.5 |

**Table S3: Sensitivity and variability of the position-derived distance readout.** The 21–40 window is a diagnostic alternative to the primary 1–20 definition.

| Analysis | Primary estimate (ranks 1–20) | Sensitivity or stability check |
| --- | --- | --- |
| Real spatial replicate $D = 500$, $C = 10^{-7}$ ($n = 5$ runs; four distinct configured seeds) | $d_{\min} = 14.3 \pm 1.5\ \mu$m (mean±SD) | Ranks 21–40: $25.4 \pm 1.9\ \mu$m. |
| Real spatial versus Cylinder, conditions with exact $D, C$ reference ($n = 23$) | 15/23 within one cell diameter (17 $\mu$m) | Across analysed neighbour windows, 13–16/23 within 17 $\mu$m. |
| Cylinder reference within-run stability (120 BM0/BM2 runs) | Position-derived $d_{\min}$ from one late snapshot | Median SD over five late snapshots: 1.5 $\mu$m. |

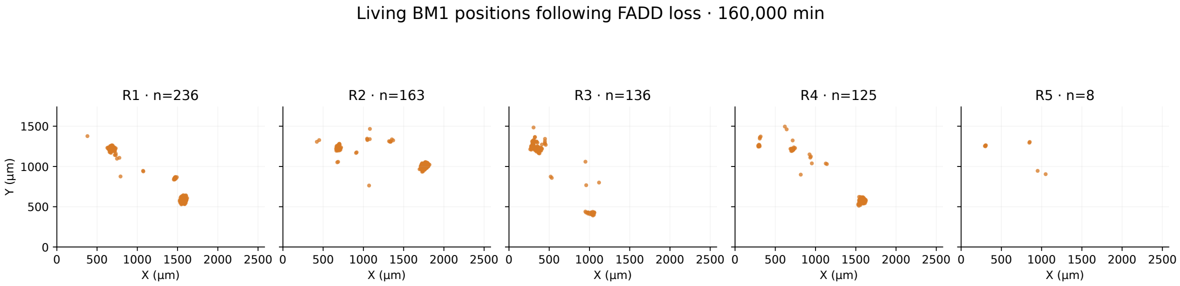


**Figure S7: Endpoint XY positions of living BM1 cells in the five FADD-off simulations.** Each panel shows one FADD-off simulation at 160,000 min, using the original per-cell spatial coordinates and identical axes. Only living BM1 positions are shown. Four simulations show expansion and R5 remains sparse.

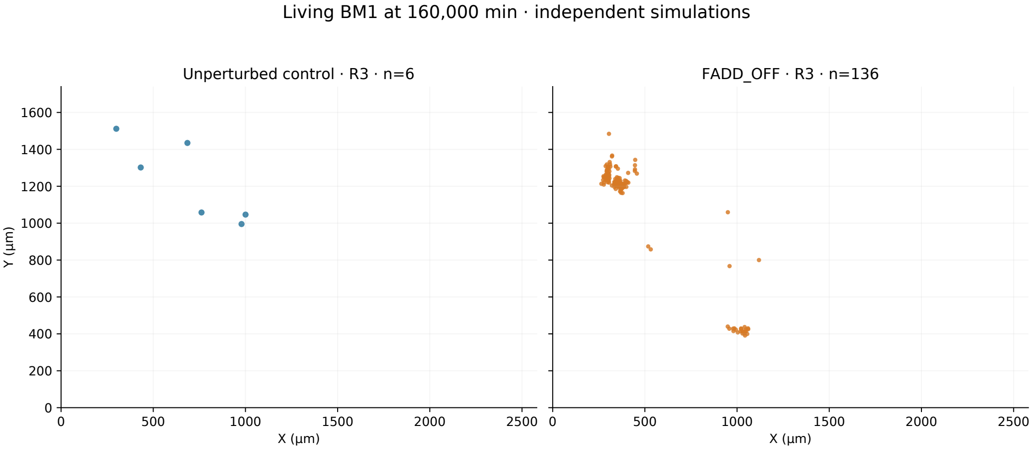


**Figure S8: Illustrative independent control and FADD-off BM1 endpoint positions.** Two R3-labelled runs at 160,000 min (control: 6 BM1; FADD-off: 136 BM1), displayed using identical XY axes. These were not restart-matched trajectories despite the shared label. The maps show BM1 positions only and do not represent a difference in local drug concentration by themselves.

#### Spatial redistribution after FADD loss

Spatial redistribution was evaluated using the same within-simulation rank $u$ as in the sensitive BM1 localisation analysis. At 80,000 min, before perturbation, the mean per-simulation BM1 rank was 0.58 in both groups (exact two-sided unpaired permutation $p = 0.99$). At 160,000 min, the corresponding means were 0.71 (controls) and 0.13 (FADD-off; $p = 0.00794$, the smallest attainable two-sided permutation probability for five runs per group). Each control mean exceeded 0.5 and each FADD-off mean was below 0.5. The endpoint pattern is a group-level redistribution towards positions closer to vascular centroids; it does not establish a causal role for the initial spatial locations in driving FADD-dependent expansion (main Fig. 5D).

Across the five control simulations, the median BM1-to-nearest-vascular-centroid XY distance at 160,000 min ranged from 190 to 288 $\mu$m, compared with 36 to 107 $\mu$m for FADD-off BM1. Figure S9 displays the corresponding cell-level distance distributions as descriptive context. Neither their number of cells nor the repeated cell positions should be treated as independent simulation replicates. Relative cell positions do not directly measure local drug concentration.

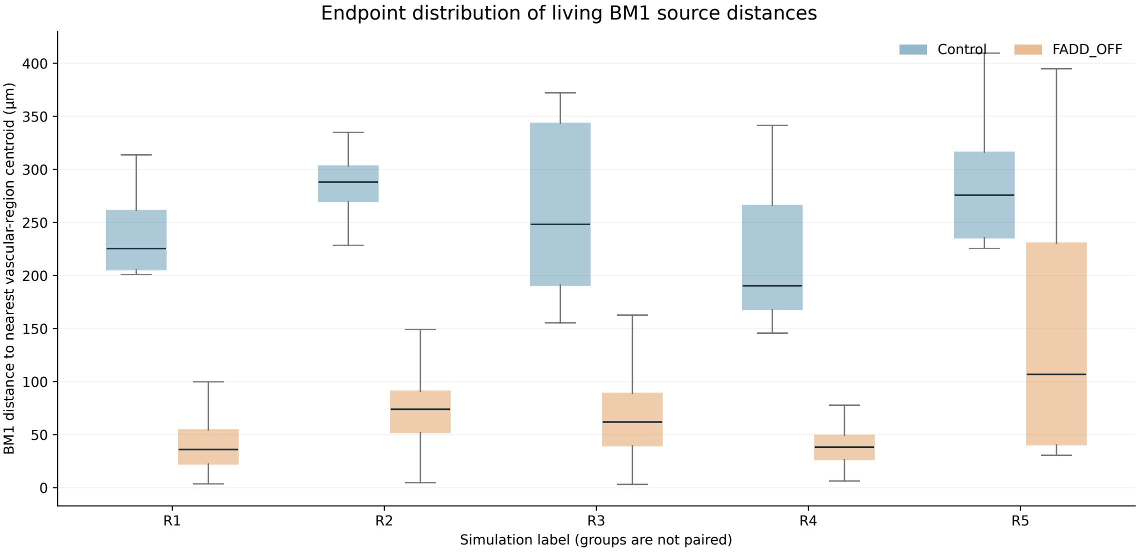


**Figure S9: Raw in-plane BM1-to-centroid distances at 160,000 min.** Each labelled group contains boxplots for the control and FADD-off endpoints; matching row identifiers do not indicate paired trajectories. The plotted observations are living BM1 cells within simulations; inference is performed at simulation level (main Fig. 5D), rather than by treating all 694 endpoint cells as independent biological replicates. No cylindrical threshold is used.

#### Limited net growth in one FADD-off simulation

The single FADD-off run with limited net expansion (R5, 11 BM1 at 80,000 min and 8 at the endpoint) nevertheless produced at least 26 new BM1 cell IDs after FADD loss and 37 distinct BM1 IDs over the observed post-intervention period. At perturbation its median BM1 pressure was 1.723; 10/11 BM1 cells had pressure above 1, eight were at least 1.5, and the mean pressure-dependent proliferation multiplier was 0.076, decreasing to approximately 0.007 at 90,000 min. This is consistent with mechanical inhibition contributing to limited expansion. The same run started with fewer BM1 than the expanding runs (11 versus 27–34); $n = 5$ does not permit the relative roles of low initial population, stochastic attrition and mechanical constraints to be separated.

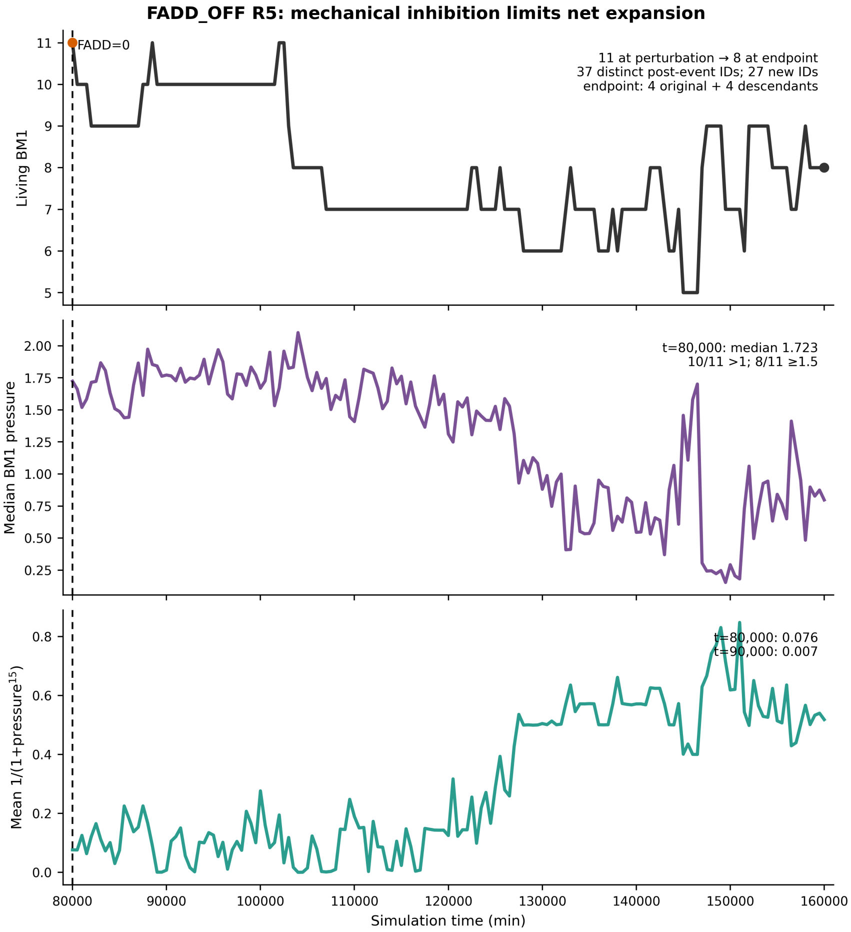


**Figure S10: Mechanical restriction and limited BM1 net expansion in FADD-off R5.** BM1 counts, median pressure and mean pressure-dependent proliferation multiplier after 80,000 min. FADD loss enabled division, but sustained local mechanical constraint coincided with a small surviving population. An initial population-size effect and stochastic attrition remain possible explanations.

#### Local endothelial fronts relative to controlled geometric references

To provide a descriptive comparison of individual vascular neighbourhoods, we measured the mean in-plane distance to the *20 nearest* surviving BM0 or BM2 cells assigned to each vascular source region in the 27 analysed Real spatial conditions. To preserve the common set of region–condition observations, this comparison is restricted to source groups with at least 40 assigned survivors even though the primary distance estimator uses only the first 20. This yields 238 BM0 observations (29 vascular groups over 27 conditions) and 99 BM2 observations (18 groups over 20 conditions); these repeated group–condition observations are not independent simulations. The 21st–40th cell window is only an additional sensitivity analysis (Table S3) and is *not* the primary estimator in Figure S11.

The local first-20 distance fell between the population-matched empirical Cylinder and Prism references in 102/238 (42.9%) BM0 observations and 40/99 (40.4%) BM2 observations. The other 136 BM0 and 59 BM2 observations fell below Cylinder, and none exceeded Prism within this evaluable cohort (Figure S11). For observations below Cylinder, the median shortfall was 32.5 $\mu$m for BM0 and 34.5 $\mu$m for BM2, so the discrepancies cannot be described as uniformly negligible. The two sets of reference values were taken from the corresponding count-derived reference tables, with within-diffusion interpolation in log concentration where required. *Although the local Spatial distance now uses ranks 1–20, the archived Cylinder and Prism references do not both represent an identically computed first-20 positional measure:* the comparison remains exploratory rather than a strictly estimator-matched validation or a universal geometric bound. Assigning only cells attributed to each source region is also different from computing the global $d_{\min}$ using all tumour cells.

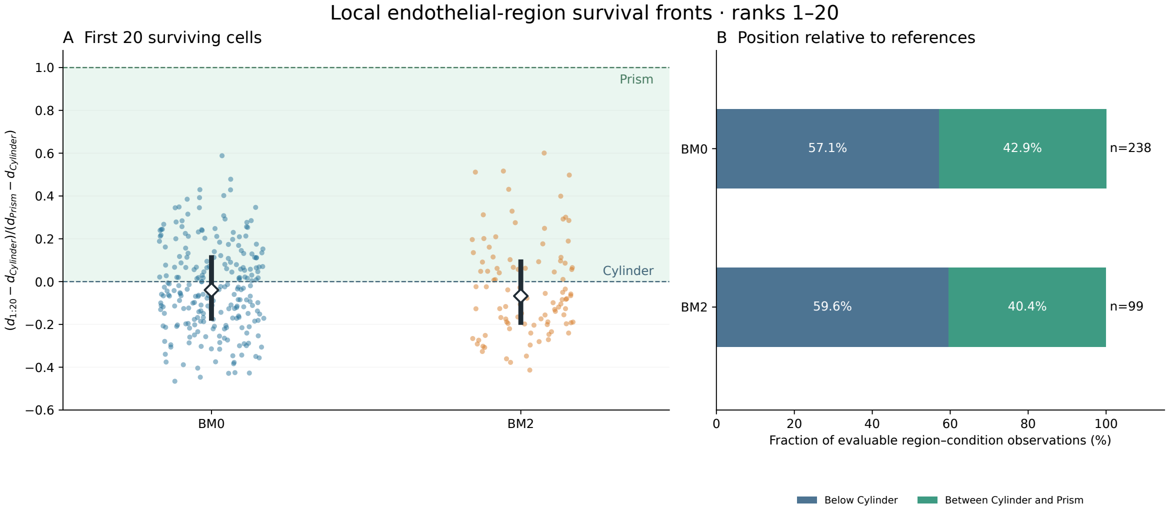


**Figure S11: Local endothelial-region survival fronts relative to empirical Cylinder and Prism references.** (A) Normalised position of the *mean XY distance to the first 20 surviving cells* assigned to each eligible vascular group, with Cylinder equal to zero and Prism equal to one. Each dot is a group–condition observation (BM0, $n = 238$; BM2, $n = 99$); diamonds mark the median and vertical segments the interquartile range. (B) Fractions of the same observations below Cylinder or between Cylinder and Prism, using the first-20 definition. None exceeded Prism in the available cohort. At least 40 assigned survivors were required to keep the analysed cohort identical to the 21–40 sensitivity dataset. Cylinder and Prism values originate from reference tables rather than a fully harmonised first-20 positional reanalysis; repeated vascular groups and conditions are not independent replicates.

### Supplementary movies

**Supplementary Movie 1. Oblique three-dimensional view of the Real spatial test.** Time-resolved view of the FADD-off simulation shown in main Figs. 1D and 5E–G ($D = 500\ \mu\mathrm{m}^2/\mathrm{min}$, $C = 10^{-7}$), showing tissue development, drug exposure and BM1 regrowth following the scheduled FADD=0 perturbation at 80,000 min. Living BM1 cells are opaque, BM0 and BM2 are semi-transparent, and the drug field is expressed as $C/C_0$.

**Supplementary Movie 2. Lateral view of the same Real spatial test.** Time-resolved side view of the same simulation, illustrating the five-layer cell slab and evolution of the population along the simulation. The vertical cell-centre coordinates are exaggerated four-fold, as in main Fig. 1E; cell size is not scaled. The apparent gaps between layers are a consequence of this visualisation.
